# Deep mutational scanning identifies individual residue contributions to SURF4 cargo receptor function

**DOI:** 10.64898/2026.12.11.770608

**Authors:** Jingcheng Wang, Laura M. Haynes, Matthew L. Holding, Brian T. Emmer, David Siemieniak, David Ginsburg

**Affiliations:** Life Sciences Institute, University of Michigan, Ann Arbor, Michigan, USA; Department of Internal Medicine, University of Michigan, Ann Arbor, Michigan, USA; Department of Human Genetics, University of Michigan, Ann Arbor, Michigan, USA; Department of Pediatrics, University of Michigan, Ann Arbor, Michigan, USA; Department of Ecology and Evolutionary Biology, University of Michigan, Ann Arbor, Michigan, USA; Department of Internal Medicine, Division of Hospital Medicine, University of Michigan Medical School, Ann Arbor, Michigan, USA

**Keywords:** Deep mutational scanning, DMS, PCSK9, SURF4, cargo receptor, intracellular trafficking

## Abstract

The cargo receptor, SURF4, facilitates the transport of a subset of secreted proteins from the ER to the Golgi. The mechanism by which SURF4 recognizes its cargos, including PCSK9, is poorly understood. We now report a deep mutational scanning analysis mapping the effects of nearly all possible single amino acid substitutions in SURF4 on PCSK9 secretion. We identified functionally critical residues intolerant of substitutions, including an intramembrane arginine 162. Arginine 162 is highly conserved but predicted to be dispensable for folding stability of SURF4. Furthermore, while this analysis identified cytosolic residues SURF4 critical for trafficking between ER and Golgi, it did not identify individual ER luminal residues critical for PCSK9 binding. These findings also provide a resource for the interpretation of SURF4 genomic mutations in humans, as well as a tool for the potential development of novel therapeutic approaches.

## Introduction

Approximately one-third of human proteins go through the secretory pathway. Most secreted proteins are co-translationally inserted into the endoplasmic reticulum (ER), then moved from the ER to the Golgi apparatus, and finally reach the plasma membrane to be released out of the cell. (Downes and Zanetti 2025) The transport of most proteins from the ER to the Golgi is mediated by the coat protein complex II (COPII), which forms at ER domains referred to as ER exit sites. The COPII coat assembles at the cytosolic side of the ER membrane, with cargo proteins recruited to the luminal domain. Cargo proteins are then transported toward the Golgi via COPII-coated vesicles or tubules (Weigel, Chang et al. 2021, Downes and Zanetti 2025).

While many proteins can move passively from the ER to the Golgi through the secretory pathway, a process called bulk flow, biochemical and genetic evidence demonstrates that some cargos are concentrated at the ER exit site via interactions with the COPII coat, with some soluble cargos requiring a transmembrane cargo receptor. (**Fig. 1A**) Soluble cargos are separated by the ER membrane from the COPII coat. Thus, cargo receptors serve as the transmembrane adaptor that recruits the cargos in the ER lumen to the ER exit site via interaction with the COPII complex at the cytosolic side of the ER membrane (Tang and Ginsburg 2023).

**Figure 1.**
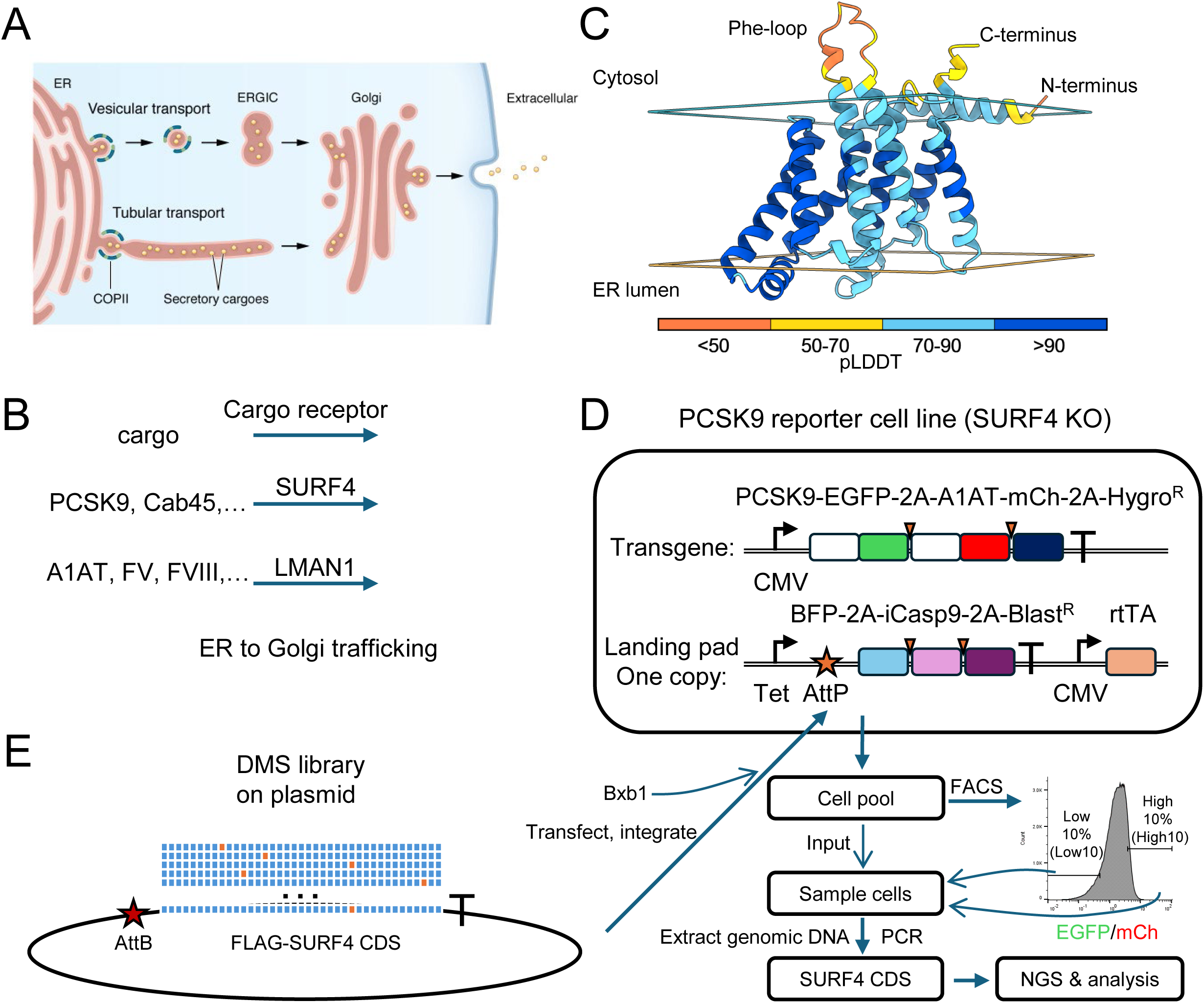
Experimental design of DMS of SURF4. (A) The secretory pathway. Reused (Tang and Ginsburg 2023) with CC BY 4.0 license. (B) The cargos and cargo receptors mentioned in this study. (C) The structural model of SURF4 predicted by AlphaFold, colored by pLDDT. (D) Schematic of the PCSK9 reporter cell line. Beginning with the 293T-based landing pad cell line, its endogenous SURF4 locus has been inactivated, and it stably expresses a transgene cassette of PCSK9-EGFP, A1AT-mCherry and Hygromycin resistance gene, linked by 2A tags. (E) The library containing SURF4 variants was transfected with the Bxb1 expression plasmid (see Methods) into the PCSK9 reporter cell line shown in D, followed by FACS sorting, and subsequent DNA sequencing and analysis.

The cargo receptor LMAN1 (also known as ERGIC-53) mediates secretion of coagulation factors such as FV, FVIII (Nichols, Seligsohn et al. 1998, Zhang, Kaufman et al. 2005, Nyfeler, Zhang et al. 2006) and A1AT (Nyfeler, Reiterer et al. 2008). Another cargo receptor, SURF4 (Erv29 in yeast) (Otte and Barlowe 2004), mediates secretion for a diverse set of cargos including but not limited to PCSK9 (Emmer, Hesketh et al. 2018), Cab45 (Tsukumo, Tsukahara et al. 2009), Sonic Hedgehog (Tang, Chen et al. 2022), proinsulin (Saegusa, Matsunaga et al. 2022) and select apolipoproteins including ApoA1 and ApoB (Wang, Shen et al. 2021, Wang, Wang et al. 2021). (**Fig. 1B**) To describe the cargo recognition scheme of SURF4, two motifs in the cargo proteins have been proposed: an ER-ESCAPE motif (Yin, Garcia et al. 2018), and a Cardin–Weintraub motif (Tang, Chen et al. 2022, Tang, Wang et al. 2022). However, secretomics studies in HuH-7 cells identified a large cargo repertoire for SURF4 without obvious dependence on either of these two motifs (Tang, Abbineni et al. 2023).

Although the structure of SURF4 has not been experimentally determined, prior work has provided insights into the biochemical function of segments of SURF4 for Cab45 and PCSK9 secretion. PCSK9 is specifically dependent on SEC24A, a COPII component, for efficient secretion (Chen, Wang et al. 2013) and a Phe-containing cytosolic loop of SURF4 (**Fig. 1C**) is required for interaction with SEC24A (Maldutyte, Li et al. 2025). The mechanisms at the luminal side of SURF4, where it supposedly interacts with the cargos for recruitment, remain obscure with a few proposed mechanisms, each requiring a set of residues for binding (Tang, Chen et al. 2022, Tang, Wang et al. 2022, Maldutyte, Li et al. 2025).

To comprehensively profile the function of SURF4 as a cargo receptor of PCSK9, we performed a deep mutational scanning analysis (Howard and Coyote-Maestas 2026) of all possible single amino acid substitutions in SURF4 on PCSK9 secretion. From the results, we identified an essential arginine residue R162 in the transmembrane domain 5 (TM5) of SURF4, with a few more residues that likely surround the charged side chain of R162 for stability. We also found other critical residues and interpreted the possible mechanisms concerning folding, interaction with cytosolic proteins and luminal cargo, with considerations for folding energy prediction and evolutionary conservation.

## Results

### Deep mutational scanning of SURF4 using PCSK9 as the reporter

A SURF4 DMS library of virtually all possible single amino acid substitutions was generated. Sequencing analysis demonstrated 97.6% coverage of missense variants with at least 0.5% frequency in the corresponding position (**Fig. S1, S2**). Synonymous mutations were also included where applicable. The DMS library was expressed in a PCSK9 reporter cell line (**Fig. 1D**) generated in the 293T-based landing pad cell line (Matreyek, Stephany et al. 2019), in which the endogenous SURF4 locus has been inactivated, and only one of the variants in the transfected library is expressed per cell. This reporter cell line (**Fig. 1D**) stably expresses a transgene cassette of PCSK9-EGFP, A1AT-mCherry and Hygromycin resistance gene, linked by 2A tags. PCSK9-EGFP serves as the reporter for SURF4 function, while A1AT-mCherry serves as an internal control (Emmer, Hesketh et al. 2018) since A1AT secretion is not dependent on SURF4. The 2A-tagged expression ensures simultaneous expression of the two fluorescently tagged cargos, which is maintained by the selection pressure of Hygromycin in the culture media (Cabrera, Edelstein et al. 2022).

The reporter cells expressing the DMS library were sorted by fluorescence-activated cell sorting (FACS) and collected for the cell pools with the highest and lowest 10% of EGFP / mCherry intensity ratio. An increased EGFP/mCherry intensity ratio should identify SURF4 variant with reduced function (**Fig. 1E**). These cells will be enriched in the sorted cell pools with the highest 10% ratio (High10). We compared the frequency of each SURF4 variant in the High10 sorted pool to the unsorted input, aggregating 4 biological replications, to compile a mutational effect landscape as a heatmap of **impairment scores** showing the per-position, per-residue effect along the full length of SURF4 (**Fig. 2A**).

**Figure 2.**
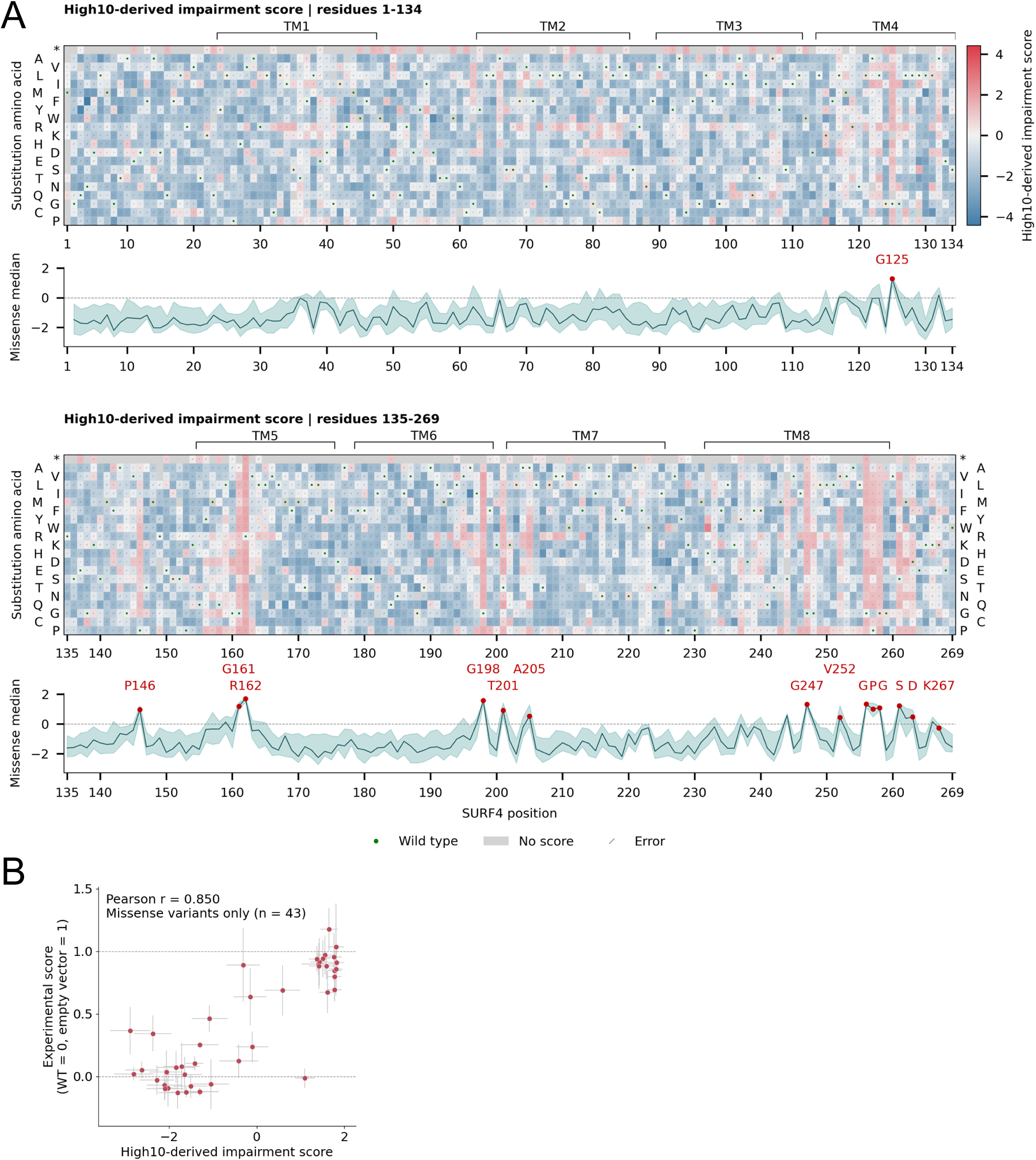
Functional landscape of SURF4 revealed by DMS. (A) The heatmap of the impairment scores for single amino acid substitutions, derived from the High10 sorted cells, calculated by Rosace-AA. The brackets above the heatmap indicate the location of each transmembrane domain. Green dots indicate the WT residues, while the impairment scores for WT were derived from the synonymous variants if applicable. Gray blocks indicate missing scores as calculated by Rosace-AA. Though stop codons (top row, *) were not included in the synthetic library design, a small number were still detected, presumably due to sequence errors during synthesis and/or PCR amplification. The gray diagonal lines in the blocks indicate relative error (see Methods). The median impairment scores of missense variants for each position are plotted below the heatmap, and the light blue indicate 20%-80% range. Select positions discussed in the text are labeled on the median plot. The gray dashed line indicates 0. (B) Selected variants were transiently expressed in the PCSK9 reporter cell line for 1 day and collected for flow cytometry analysis of the EGFP / mCherry intensity ratio. The individually measured median EGFP/mCherry ratios of 43 missense variants were normalized and correlated with the corresponding High10-derived impairment scores. Error bars are SD.

To further validate the results of this massively parallel screen, we individually analyzed 43 distinct missense variants, covering a wide range of **impairment scores**. (**Fig. S4A**). As shown in **Fig. 2B**, the **impairment scores** measured in the DMS correlate well with the individual experimental tests, while the expression levels were generally detectable as measured by Western blot (**Fig. S5**), indicating that the DMS result could represent the mutation effects. A heatmap derived from the variants sorted for the lowest EGFP/mCherry intensity ratio (Low10) was also generated (**Fig. S3A**), demonstrating strong overall correlation with the data from the High10 sorted pool (**Fig. S3B**) and a weaker correlation with the experimental measurements (**Fig. S3C**).

### Analysis of the DMS results

The N-terminus of SURF4 has been shown experimentally to face the cytosol (Wang, Wang et al. 2021), and it has been annotated as a 5-pass transmembrane protein in Uniprot (O15260) (Bateman, Martin et al. 2024), though other structural models, including AlphaFold, predict SURF4 as an 8-pass transmembrane protein (Jumper, Evans et al. 2021, Maldutyte, Li et al. 2025, Bertoni, Tsenkov et al. 2026). A map of the median **impairment scores** for all missense variants at each position onto the AlphaFold (Bertoni, Tsenkov et al. 2026)-predicted structural model SURF4 is shown in **Fig. 3**.

**Figure 3.**
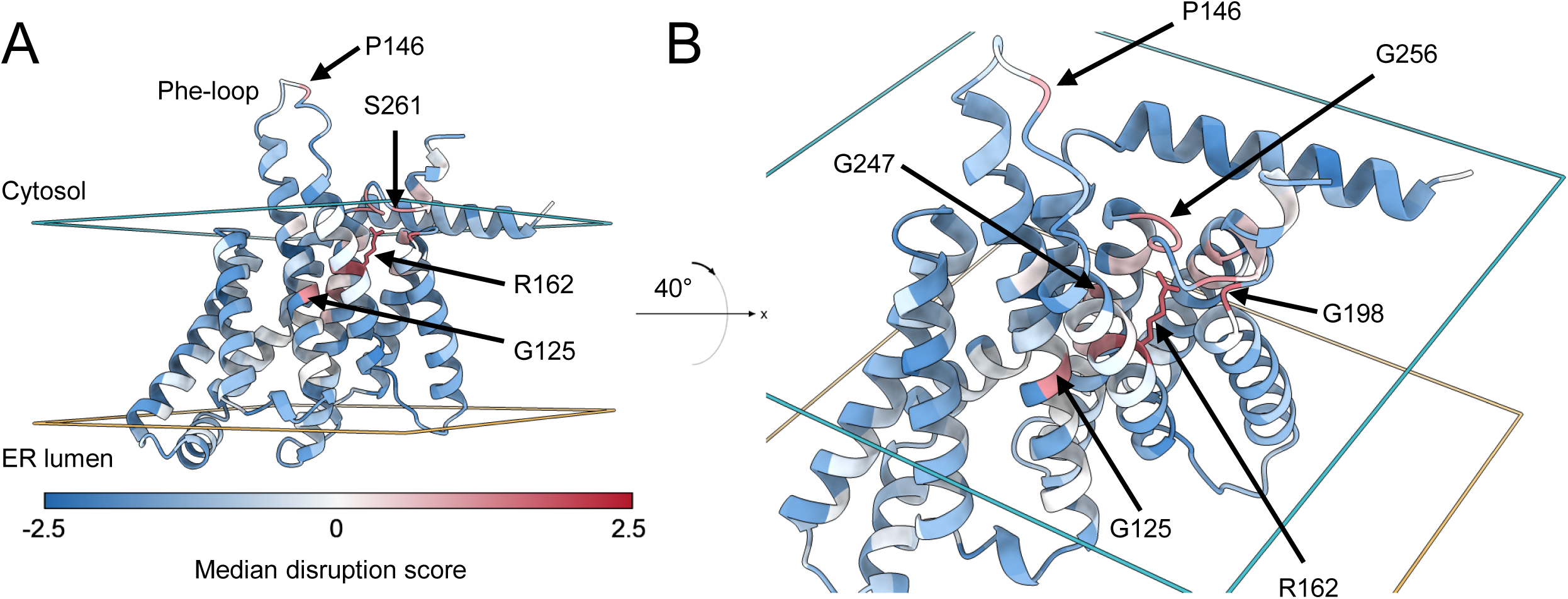
The AlphaFold-predicted structure of SURF4 is colored with median disruption scores of each position. Using High10-derived impairment scores. The side chain of R162 is displayed.

A prominent cluster of residues with very low tolerance for amino acid substitution is evident at intra-membrane arginine R162 in TM5, and several residues surrounding its guanidine head group positioned near the cytosolic boundary of the membrane, including G198, T201 between TM6 and TM7, A205 of TM7, V252 of TM8, and G256, P257, G258 at the C-terminal tail. Of note, no single amino acid substitution is tolerated at R162 (**Fig. 2A**), not even lysine, suggesting a particularly critical role, with the surrounding residues potentially stabilizing the charged guanidine head group at the putative membrane-aqueous interface.

In addition, three mid-transmembrane glycine residues: G125 of TM4, G161 next to R162 and G247 of TM8 are also highly intolerant of substitutions, indicating important roles in SURF4 function, potentially as facilitators for close packing between transmembrane helices (Javadpour, Eilers et al. 1999, Jiang, Andersson et al. 2016) or provide conformational flexibility (Langosch 2026).

Of note, residues particularly sensitive to amino acid substitution were not observed at the ER luminal face of SURF4, where binding to its PCSK9 cargo could be anticipated. There are, however, two places at the cytosolic face that are prone to be disrupted by mutations: P146; S261 and D263 (**Fig. 3**).

P146 is in the loop between TM4 and TM5, termed as the Phe-loop (Maldutyte, Li et al. 2025). When studying another SURF4 cargo, Cab45, mutagenesis of 6 residues from 142FAGVPT to 142GSGSGS resulted in a secretion-deficient SURF4 variant, while still able to crosslink to Cab45. They observed a reduced co-localization with Sec31A, a COPII subunit marking the ER exit site, and reduced contact with Sec24A, suggesting the critical role of these 6 residues in SURF4-Sec24A interaction. (Maldutyte, Li et al. 2025) Albeit different cargos, the interaction pattern at the cytosolic side of SURF4 with Sec24A could be similar: The Phe-loop likely contributes to SURF4-Sec24A binding for PCSK9 trafficking, and the DMS results narrowed down the critical residue to P146, with a decreasing trend of **impairment scores** towards the F142. Looking closer, P146 is least disrupted by substitution to C/V/I, which suggests a requirement for a hydrophobic environment with a specific shape. AlphaFold prediction of SURF4-SEC24A complex reports low ipTM < 0.5 for the complex and low pLDDT of <50 at this loop of SURF4 (**Fig S7A, S7B**) (Abramson, Adler et al. 2024), making it difficult to interpret the structural implications because the baseline conformation is of poor confidence.

Residues S261 and D263 are modeled in the C-terminal tail after the last transmembrane domain TM8. They overlap with the “diacidic signal” (D263, E264) that has been described as critical for SURF4-Sec24C binding, with no significant disruption of SURF4-Sec24A binding. (Maldutyte, Li et al. 2025) Our DMS results suggest that a point mutation of either S261 or D263 to most other residues will result in a decrease of PCSK9 secretion, leading to an alternative explanation of the role of these residues: As polar residues, they may be involved in the packing and stabilizing of the positively charged R162 side chain mentioned above, although we could not rule out the possibility of them directly interacting with Sec24 without further specific experimental evidence.

The interaction with R162 may also explain that at individual mutation levels, between residues 191-210, we see a pattern in which positively charged substitutions (R and K) are less tolerated than substitutions to negatively charged D and E. This is the region that surrounds R162, and it is likely that a negatively charged residue, although in the transmembrane membrane section, could help stabilize the protein by neutralizing the positive charge from R162.

### Structural modeling suggests the need for packing of arginine 162

To delineate the roles of those immutable SURF4 residues discussed above, we performed a systematic computational structural biology analysis for the variant effect on the folding energy of SURF4 using the Rosetta modeling framework (Leaver-Fay, Tyka et al. 2011) as described in the Methods section. Briefly, the WT and all possible single amino acid variants were processed through FastRelax (Tyka, Keedy et al. 2011) to adopt their optimal conformations. (**Fig. 4A**). The calculated Rosetta energy (Samanta and Gray 2024) difference (ΔRE) represents a relative estimation of ΔΔG, the change in folding free energy from the WT to the mutants.

**Figure 4.**
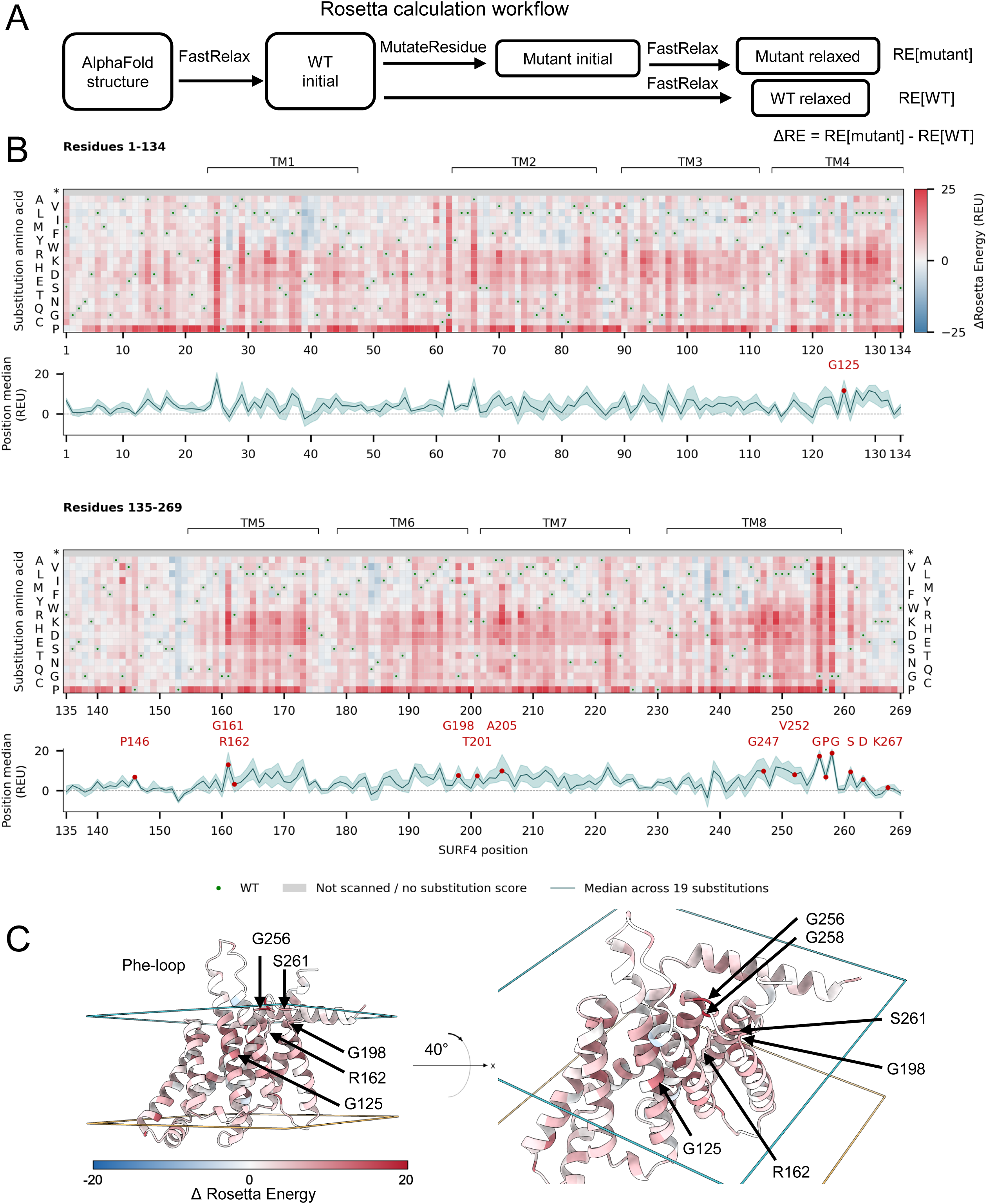
Mutational landscape of folding energy changes predicted by Rosetta. (A) The calculation workflow for Rosetta prediction (See Methods). (B) The landscape showing the Rosetta Energy change (ΔRE) introduced by each single residue substitution in SURF4. The median (20%-80% shade) at each position is plotted below the heatmap. (C) The AlphaFold-predicted structure of SURF4 is colored with median ΔRE of each position. The side chain of R162 is displayed, colored with its corresponding median.

The resulting mutational landscape of folding effect is generated as **Fig. 4B**, with the medians for each position mapped to the AlphaFold SURF4 structure in **Fig. 4C**. Worse folding stability (higher ΔRE) is generally observed when substituting transmembrane residues with charged residues or proline. In comparison, DMS results did not highlight all such substitutions, but they do share some of the most disruptive mutations. To facilitate the visual interpretation, the top 5% and 5-10% disruptive mutations in the two heatmaps were highlighted in **Fig. 5**. A sharp contrast appears for R162 (denoted by red * marks on the heatmaps), of which nearly all substitutions resulted in loss of function of SURF4 in DMS (**Fig. 5A**), but not much disruption for folding (**Fig. 5B**). This aligns with the general concept that charged residues such as arginine are usually unfavored in the hydrophobic transmembrane regions because of the charged side chains (Hedin, Illergård et al. 2011). However, the residues described above that surround the charged head group of R162 seem to be important for the proper folding: We observed a general unfavorable trend for mutations at A205, G256 and G258, and less so for G198, T201, V252, P257, S261 and D263 although they still have higher median ΔRE compared to baseline and nearby positions. These folding predictions suggest that R162, although generally unfavored in the transmembrane region, persists in SURF4 for its function and requires those surrounding residues to accommodate and properly pack it for the proper folding of the protein.

**Figure 5.**
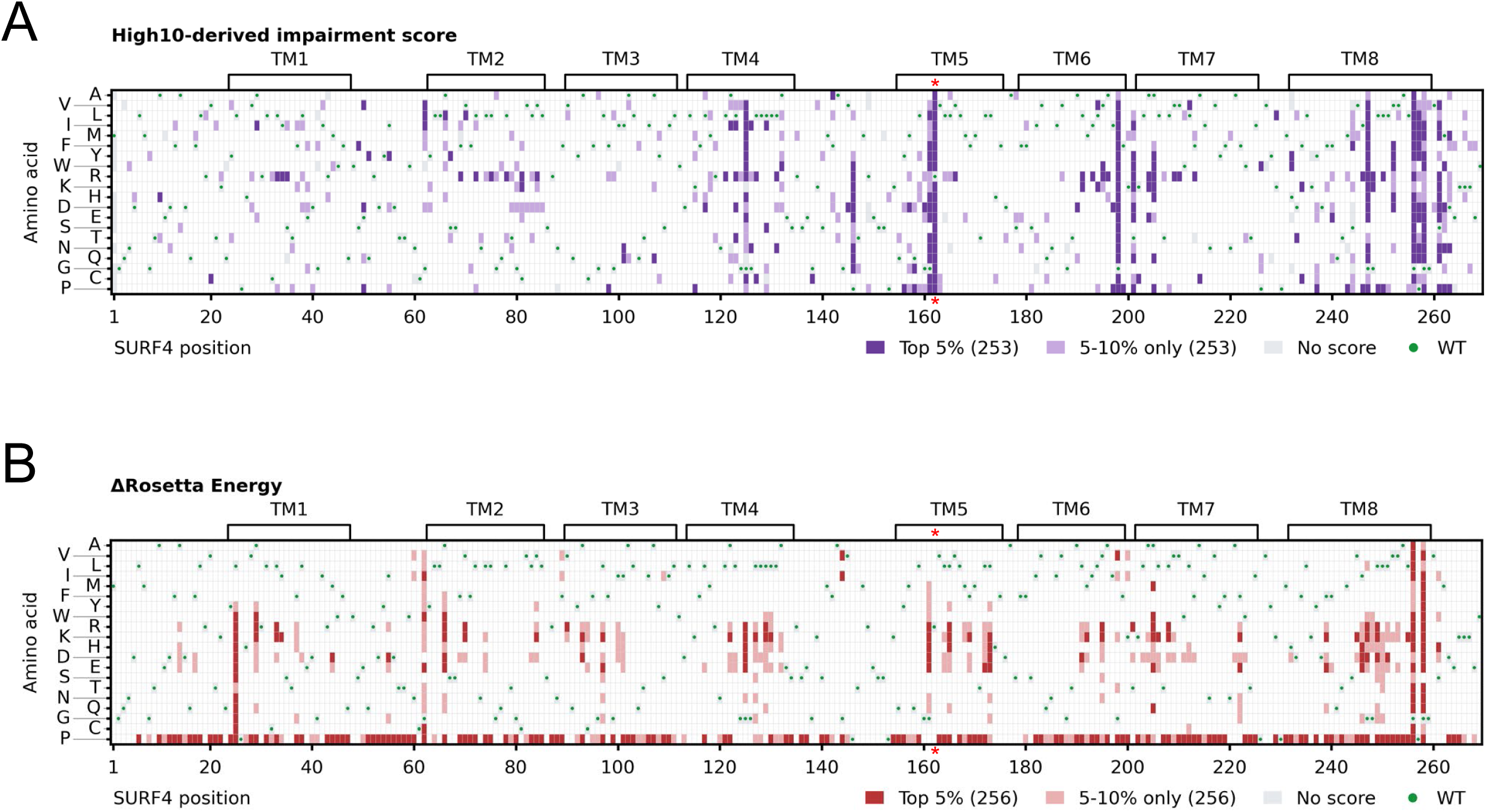
Top-ranked missense variants by (A) High10-derived impairment scores and (B) Rosetta ΔRE are highlighted. The brackets above the heatmap indicate the transmembrane domain regions. Green dots indicate the WT residues. R162 is highlighted by red asterisks.

Likewise, other immutable SURF4 residues found in DMS results could also be roughly categorized into functionally or structurally important ones. The three glycine residues mentioned above, G125 of TM4, G161 next to R162 and G247 of TM8 all showed less stable folding when substituted, making them more likely to be of structural importance for the protein. On the other hand, the cytosolic Phe-loop, which was shown important for Sec24A and contains the crucial P146 identified by DMS, is not a hotspot for folding disruption by single residue variants. This calculation did not take its binding partner into account, so the observation aligns with the theory that the Phe-loop is primarily acting as functionally important residues for binding, rather than for folding stability of SURF4 itself.

### Evolutionary analysis reveals a similar set of conserved residues

The observations above lead to a hypothesis that R162 is critical for the cargo-receptor function of SURF4, and the prediction that R162 should be deeply conserved across evolutionary time. We thus queried and aligned the SURF4 genes across species using EVCouplings (Hopf, Green et al. 2019). We then calculated a conservation score at each well-covered position as one minus the normalized Shannon entropy of sequence-identity-weighted amino acid frequencies (**Fig. 6A**). Among the most conserved residues, we found that R162, G198 and G256 are 100% conserved across all SURF4 homologs. Those other R162-surrounding residues are also highly conserved. (**Fig. 6A**) This indicates a strong purifying selection for R162 and its surrounding residues, supporting the hypothesis above that R162 is functionally critical, while G198 and G256 help stabilize this charged residue stemming from the hydrophobic core of the membrane.

**Figure 6.**
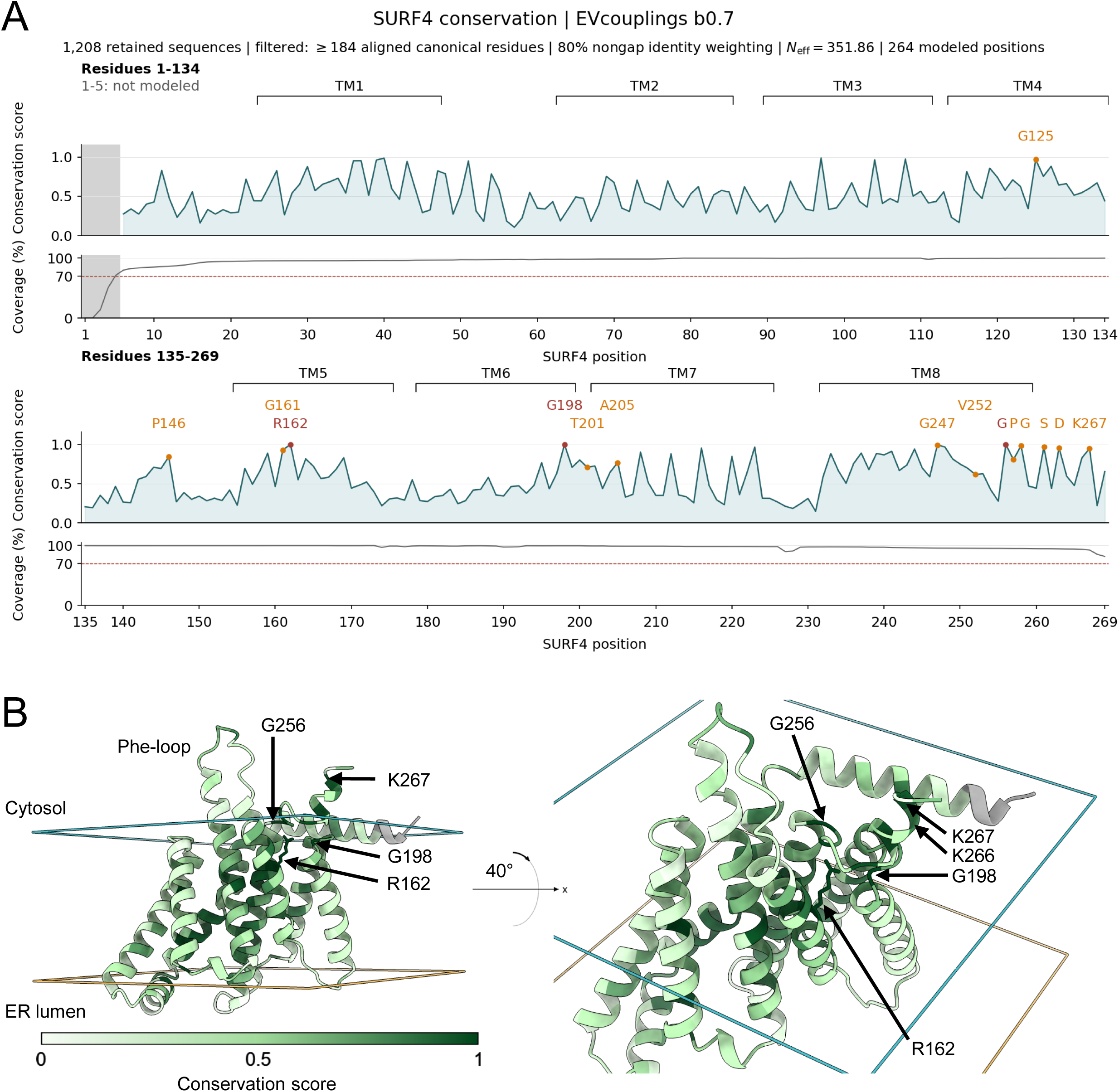
Positional conservation scores of SURF4. (A) The conservation scores (See Methods) for each position of SURF4 are plotted, with the underlying positional coverage of the analyzed SURF4 homologs plotted below. (B) The AlphaFold-predicted structure of SURF4 is colored with conservation scores of each position. The side chain of R162 is displayed, colored with its corresponding median.

High degrees of conservation also appear for many TM residues, indicating a conserved interhelical fold of SURF4 (**Fig. 6B**). At the cytosolic side, the conservation at the Sec24-contacting Phe-loop displayed a similar trend as in DMS: Descending conservation from P146 to F142. Another conserved region is the tri-lysine at 265-267, the last third to fifth residues of the protein, with an increasing trend of conservation towards K267. This aligns with previous studies on the di-lysine motif at the C-terminal end which serves as their signal for ER retention or retrograde retrieval to the ER. The lysine at the third residue from the C-terminus is required (Jackson, Nilsson et al. 1990, Goepfert, Shaw et al. 1997), which aligns with the highest conservation of K267 among the three. This tri-lysine motif in SURF4 has also been proven critical for its ER retention (Mitrovic, Ben-Tekaya et al. 2008, Yin, Garcia et al. 2018, Deng, Chong et al. 2020, Mukai, Ogawa et al. 2021, Wang, Wang et al. 2021). In DMS results, this trend was only observed in the Low10-derived SURF4-derived scores (**Fig. S3A**), implying that the High10-derived SURF4-derived **impairment scores** may have worse resolution for subtle effects because of the enrichment of the extreme effectors (**Fig. S4A, S4B**).

## Discussion

The outstanding finding in this study is the highly conserved and immutable R162 stemmed in the transmembrane region, with its guanidine headgroup pointing towards the cytosolic boundary of the membrane, where it is surrounded by a set of residues. We reason that these residues, also conserved and immutable, are important to cover for the disruption that R162 would otherwise introduce to the folding of SURF4. This conformation of arginine and lysine has been described and studied, sometimes referred to as a “snorkeling” phenomenon (Strandberg, Morein et al. 2002, Kim, Schmidt et al. 2013, Ulmschneider, Ulmschneider et al. 2017). Many of those studies used single-pass membrane proteins as models, and described helix tilting, interaction with polar lipid headgroups, local membrane remodeling and defects as possible explanations for the stabilized charged residue stemmed from the transmembrane domain. Notably, a DMS on the tail-anchor domain of yeast Fis1p demonstrated the accommodation of lysine and arginine across most positions of this single-pass membrane protein (Keskin, Akdogan et al. 2017).

For the predicted structural model of SURF4, the charged guanidine headgroup is near the lipid-water interface, and surrounded by those immutable residues near the cytosolic boundary of other transmembrane domains, which could lead to additional explanations for the fit of R162: While it is feasible to apply the same theories above that applied for single-pass membrane proteins, the electrostatic interaction of R162 guanidine group with the backbone and side chains of the surrounding residues could also contribute to the stability of R162. This could explain why they are intolerant for substitutions in both the DMS and Rosetta results. Since all the structural models used in this study have not been experimentally validated yet, it remains elusive whether any of these potential explanations is applicable without further experiments.

At the cytosolic side, we validated the importance of the Phe-loop and the C-terminal tri-lysine motif with positional resolution. Further analysis suggested that they mattered in PCSK9 secretion not because of folding requirements, but for their putative functions of interacting with COPII for anterograde trafficking from the ER, and with COPI for retrograde trafficking back to the ER (Harter and Wieland 1998), respectively. The DMS results include even more information than we could cover, and provide a useful resource for the interpretation of SURF4 genomic mutations in humans. The ability to alter the secretion of its cargos could also facilitate potential development of novel therapeutic approaches.

As the present study only covered single amino acid substitutions, it is not surprising that we did not identify any individual luminal residue that would abolish PCSK9 secretion, and thus PCSK9 recognition. A few SURF4 variants with impaired cargo binding have been reported, each with a few residues mutated from WT. Individually, E50, D53 or D56 (Tang, Chen et al. 2022, Tang, Wang et al. 2022), did not stand out as immutable residues in DMS, nor did E39, D40, Y54, F116, Y108, I110, F234 or Y237 (Maldutyte, Li et al. 2025). This implies that SURF4 may utilize a network of residues to bind its cargos, and single residue substitution may not be sufficient to disrupt cargo binding. Furthermore, transmembrane chaperons such as TMED10 (Maldutyte, Li et al. 2025) may also contribute to the interaction with PCSK9, which may associate with the transmembrane region rather than the luminal face. Further work on specific cargos and interaction sites is required to better understand its mechanisms. Alternatively, mutational scanning strategies that introduce combinatorial mutations may potentially provide deeper information about the SURF4-cargo binding (Olson, Wu et al. 2014, Poelwijk, Socolich et al. 2019, Huttinger, Haynes et al. 2021, Tsuboyama, Dauparas et al. 2023, Faure, Martí-Aranda et al. 2024).

The other limitation of this study is that only one cargo, PCSK9, was used as DMS readout. This will limit the interpretation mostly at the luminal side where SURF4 should contact its cargos, and may also be less representative for cargos that do not share the same Sec24 paralog for SURF4-mediated trafficking, such as Cab45 (Maldutyte, Li et al. 2025). Even with one cargo, the mutational effects observed in the present study could potentially originate from multiple aspects like folding stability, functional contacts, and what remains to be uncovered for R162.

As a charged residue in the transmembrane segment, R162 likely does not benefit the stability of this 8-pass transmembrane protein, but still showed extreme conservation in SURF4, which implies a critical role it plays in SURF4 function. With its cytosolic orientation, and the high frequency of glycine appearing in the surrounding residues and the intra-helix immutable residues, one could hypothesize that R162 might create a potentially positively charged contact site with a cytosolic protein, which is important for its function. This contact may vary when contacting different cargos, and the difference may be transmitted from the luminal to cytosolic side via the movement of helixes and the packing residues around R162, potentially explaining how SURF4 mediates a large set of cargos by mechanisms that vary in aspects such as the preference for cytosolic Sec24 paralogs and any transmembrane chaperons such as TMED10 for PCSK9.

Overall, this study highlighted the value of deep mutational scanning as a high-throughput experimental data source for biochemical research on the mechanisms of protein functions. Computational approaches, including AlphaMissense (Cheng, Novati et al. 2023, Tordai, Torres et al. 2024) (**Fig. S9**), our Rosetta thermodynamic calculations (**Fig. 4B**, **5B**) and EVCouplings predictions (**Fig. S8A, S8B**) do not uniformly identify R162 as the most critical residue, unless the surrounding residues drew enough attention. Our study lays the foundation for further work on mechanistic research on SURF4-mediated trafficking. Particularly, other cargos in the large repertoire of SURF4 can be studied by the same DMS strategy, leading to deeper understanding of how cargo recognition is achieved by SURF4.

## Acknowledgement

We thank Xiao-Wei Chen, James Morreisy, Matthew O’Meara, Wenzhao Dong, Wilhelm Salmen, Christopher Bidlack and Mary Underwood for thoughtful discussions.

We thank Douglas Fowler for sharing 293T LLP-iCasp9-Blast cell line (Matreyek, Stephany et al. 2019) and relevant procedures.

The plasmids pCAG-NLS-HA-Bxb1 (Addgene #51271) (Hermann, Stillhard et al. 2014), AttB _EGFP (Addgene #171597) (Shukla, Roelle et al. 2021) were gifts from Kenneth Matreyek.

We thank Life Sciences Institute IT for computation resources support. We thank University of Michigan BRCF Flow Cytometry Core (RRID: SCR_026697) for support on cell sorting. We thank the Advanced Genomics Core at the University of Michigan (RRID:SCR_025788) for library prep and next-generation sequencing. We appreciate the advice and help from the Ginsburg lab. Especially, we thank Beth McGee for operational support in the lab.

## Methods

### Plasmids and other nucleic acids

Various standard cloning and mutagenesis techniques have been used in this study, with the resulting plasmids validated by targeted Sanger sequencing of the edited region and/or whole plasmid sequencing. The list of plasmids used in the study is attached in supplementary materials, and the plasmids and sequences are available upon request. Notably, pCAG-NLS-HA-Bxb1 (Addgene #51271) (Hermann, Stillhard et al. 2014), AttB _EGFP (Addgene #171597) (Shukla, Roelle et al. 2021) were gifts from Kenneth Matreyek. The plasmid pcDNA3.1-two-color-reporter-T2A-Hygro, which was used for generation of the landing pad cell line stably expressing PCSK9-EGFP and A1AT-mCherry, was assembled by deleting the Neomycin resistance gene from pcDNA3.1 and replacing its CMV-driven coding region with 2A tag-linked PCSK9-EGFP, A1AT-mCherry and Hygromycin resistance gene from pDEST PCSK9-GFP-2A-A1AT-mCh plasmid (Emmer, Hesketh et al. 2018). This design mitigates the silencing of the CMV-driven transgene in stable expression cell lines (Cabrera, Edelstein et al. 2022). Plasmids W2026-D08 and D10 to D61 were all derived via QuikChange Lightning Multi Site-Directed Mutagenesis Kit (Agilent 210513) from W2026-D09 synthesized by Twist.

The DMS variant library was synthesized by Twist as a cloned plasmid pool. It contains all the possible single residue substitutions and synonymous variants where applicable. There were 15 N (random nucleotides) placed 35 bp downstream of the stop codon of SURF4, intended as barcodes, but not used in this study. It was amplified with NEB 10-beta electrocompetent E. coli cells (NEB C3020K) and extracted with NucleoBond Xtra Midi Plus kit (MACHEREY-NAGEL 740412.50) for use in cell transfection. The SURF4 coding region was extracted by PCR with a pair of primers spanning the SURF4 coding region on the plasmid and deep sequenced following similar procedure in the “DMS: sequencing library preparation” below. We observed highly similar variant coverage before and after amplification (**Fig. S1 Error! Reference source not found.**).

The single guide RNA used for SURF4 KO, the primers used in SURF4 knock-out validation, the primers used for DMS library amplification from genomic DNA are attached in supplementary materials and mentioned in sections below. Primer sequences for plasmid construction are available upon request.

### Cell line

Our cell line for deep mutational scanning was generated from of 293T LLP-iCasp9-Blast, which was a gift from Doug Fowler (as seen in Fig. 2C of their study (Matreyek, Stephany et al. 2019)). The genome of 293T LLP-iCasp9-Blast cell line contains one copy of the “landing pad” sequence, which contains a Tet-on system-driven expression module of a BFP, an inducible caspase-9 (iCasp9) and a Blasticidin resistance gene, linked by 2A tags. An AttP site sits in front of this module, so that when the donor plasmid (containing an AttB site in front of the SURF4 CDS in the library) and a Bxb1 recombinase-encoding plasmid are transfected into the cells, the landing pad will be incorporated with the donor plasmid at the AttP site, inserting the CDS following AttB to the downstream of the Tet-on promoter and silencing the original expression module. The incorporation can only occur once per landing pad, ensuring one variant per cell. The un-incorporated cells still express the iCasp9 in the expression module, and thus will be killed upon adding the induction agent AP1903. The cell line was first transfected with plasmid W2026-D-07 to stably express PCSK9-EGFP, A1AT-mCherry and Hygromycin resistance gene, and then knocked out of SURF4 by using a single guide RNA targeting SURF4 (TCCGAGCTGCATGTACTGTT) (Tang, Abbineni et al. 2023) (synthesized by IDT), Cas9-GFP (IDT 10008100) and Lipofectamine CRISPRMAX (Invitrogen CMAX00001) according to manufacturer’s instructions. Single cell lines were isolated by limited dilution in 96-wells, two KO clones were generated from one stable W2026-D-07 expressing cell line. The two final cell lines for experiments (named F77 and F79) were validated by genomic PCR amplification of the sgRNA targeted region, where frame shifts were observed.

The cell lines used in this study were cultured following standard protocols at 37°C and 5% CO2. The basic medium is DMEM, high glucose, GlutaMAX Supplement, pyruvate (Thermo Fisher 10569044), supplied with 10% Fetal Bovine Serum (Sigma F4135-500ML), 10 units/ml of penicillin and 10 μg/ml of streptomycin (Thermo Fisher 15140122). Other induction and selection agents are indicated in sections below.

Plasmid transfection was conducted with Lipofectamine 2000 (Thermo Fisher 11668019) and Opti-MEM (Thermo Fisher 31985062) according to manufacturer’s instructions. For the validation tests of individual SURF4 variants as seen in **Fig. 2B**, 1 μg of the expression plasmid was transfected with 8 μl of Lipofectamine 2000 into a well of 6-well plate, in which the F77 cell line was seeded at 5 x 10^5^ cells per well the day before transfection. On the next day of transfection, cells in each well were washed once with DPBS (no calcium, no magnesium, Thermo Fisher 14190250), detached with DPBS and split into two halves, one for flow cytometry, while the other was collected for Western Blotting.

### Flow cytometry

Flow cytometry was conducted at University of Michigan BRCF Flow Cytometry Core using the Thermo Fisher Bigfoot for all sorting experiments and the individual variant testing as seen in **Fig. 2B**. The Bigfoot and a Bio-Rad Ze5 were used for routine analysis in this research. The procedure for sorting experiments is covered in DMS: cell handling section.

For individual variant analysis experiments, the transfected cells collected as above in DPBS were filtered into 5 ml test tubes with strainer caps (Falcon 352235) and kept at 4°C or on ice until being transferred to the flow cytometer. All relevant fluorescence information were recorded in fcs files. FlowJo v10.10.0 was used to analyze the results. The cells in each sample were filtered through single cell gates (same gates for samples within the same day), and then measured for the median of the variable “EGFP/mCherry”. A python script was then used to normalize the measurements using WT as 0, empty FLAG vector as 1, and summarize them into **Fig. 2B** and **Fig. S3C**. At each of the three biological repeats, if any transfection of FLAG-WT or empty-FLAG-only samples was measured twice in two transfected wells (flow samples), the average value was used.

We noticed that some values appear multiple times for different samples. Analysis found that all medians measured by FlowJo were close to 10^(6k/4096 - 3) for integer k: We suspect this a limitation of FlowJo because of the binning of values in the histogram and subsequent measurements. When using another method (a script based on the python package FlowKit (White, Quinn et al. 2021)) to re-analyze the data with the gates and statistics as set in the FlowJo, we could replicate the median values with less than 0.216% difference compared to the FlowJo medians, without any replicate values. Thus, we kept using the FlowJo output for analysis in **Fig. 2B** and **Fig. S3C**.

### Western blot

For the cells collected from DPBS suspension, they were collected into deep well plates, pelleted at 500 x g for 2 min, transferred to 200 μl 96-well plates and pelleted again to reduce the DPBS volume down to 100 μl. Then lysed with 100 μl 2x NP-40 lysis buffer (1x contains 50 mM Tris-HCl pH 7.5, 150 mM NaCl, 1% NP-40 (Sigma 492018-50ML)). Centrifuge 1500 x g for at least 1 min to pellet insoluble membrane, then take the supernatant as the cell lysate, which was stored at −20°C. The lysate was mixed with 4x Laemmli Sample Buffer (Bio-Rad 1610747) and DTT (final concentration 50 mM) at room temperature, then loaded onto Invitrogen Novex Tris-Glycine Gels (10%, 12%, 14% or 4-20%) for SDS-PAGE. The gels were then loaded to iBlot™ 2 Transfer Stacks (Invitrogen, nitrocellulose) and transferred at 20V for 5min. The membranes were blocked with 5% non-fat milk in PBST (Sigma P3563) for 1 h at room temperature, incubated with primary antibodies in 5% non-fat milk at 4°C overnight or room temperature for 1-2 h, and then washed three times with PBST. For fluorescently conjugated primary antibodies, direct imaging was obtained in Bio-Rad ChemiDoc MP System. Precision Plus Protein Kaleidoscope Prestained Protein Standards (Bio-Rad 1610375) was used for marking.

Antibodies used in this study: 750-Rb-FLAG: Proteintech CL750-20543 (dilution ∼1:5000). 647-Rb-Actin: Proteintech CL647-81115 (dilution ∼1:5000).

### DMS: cell handling

The cell lines F77 and F79, featuring the landing pad, reporters, and SURF4 KO as described in the Cell line section, were used for the DMS. For the DMS reported in this study, 4 total biological repeats were analyzed (2 each from cell lines F77 and F79).

The cells were seeded at approximately 4.5 x 10^6^ cells per 10 cm dish on day 0. The culture media was supplied with 1 μg/ml Doxycycline (referred below as DOX, Sigma D5207-1G), 10 μg/ml Blasticidin S (referred below as Blast, Corning 30100RB), and 200 μg/ml Hygromycin B (referred below as Hygro, Corning 30240CR). On day 1, one such 10 cm dish was changed to media supplied with DOX and Hygro, and received transfection of 1 μg Bxb1 plasmid (W2026-D-02) and 12 μg of the donor plasmid containing the SURF4 DMS library, with 120 μl Lipofectamine 2000. As technical controls, a parallel 10 cm dish of cells were transfected with 1 μg Bxb1 plasmid and 12 μg of the donor plasmid containing EGFP (W2026-D-01) or mCherry (W2026-D-04) or both and went through the same selection procedure as the DMS experiment.

The cells were then maintained at below ∼70% confluency by splitting with 0.25% Trypsin-EDTA (referred below as trypsin, Thermo Fisher 25200056) in the same media when needed. On day 5, the media was changed to be supplied with DOX, Hygro and 10 nM AP1903 (MedChemExpress HY-16046). Most cells would die because they were not incorporated with the donor plasmid into the landing pad. On day 7, the media was changed to be supplied with DOX and Hygro. The cells were then expanded to 15 cm dishes. Usually, three 15 cm dishes were used per sorted sample.

To prepare the cells for FACS, the cells were washed with DPBS, detached with trypsin and neutralized with culture media. Then the cells were collected and centrifuged at 50 x g for 3 min, washed with DPBS and centrifuged at 50 x g for 3 min again. Then the pellet was resuspended with 7.5 ml cold (4°C) DPBS. 0.3 ml cell suspension was taken as input sequencing sample as kept at 4°C until genomic DNA isolation. The remaining suspension was added with 1x eBioscience Fixable Viability Dye eFluor 780 (Thermo Fisher 65-0865-14) and incubated in dark at 4°C for 10 - 30 min. The cells were then pelleted and washed with cold DPBS at 50 x g for 3 min, then resuspended with 4.5 ml cold DPBS. The suspension was filtered through the strainer caps of the 5 ml test tubes (Falcon 352235), kept on ice until loaded for sorting with the Bigfoot sorter. When sorting, the cells were first filtered through gates for single cells based on FSC and SSC, then gated for low eFluor 780 for living cells, excluded the extremely low and high (<0.1% excluded) EGFP intensity and mCherry intensity, and then plotted for the histogram of EGFP divided by mCherry (EGFP/mCherry). The cells with lowest 10% and highest 10% of EGFP/mCherry were sorted into Low10 and High10 collection tubes. Typically, 20-30 million cells were sorted, and each collection tube recorded approximately 1-2 million cells collected. The input and collection tubes were kept at 4°C.

### DMS: sequencing library preparation

The sorted cells and the input cells were extracted for genomic DNA with NEB Monarch Spin gDNA Extraction Kit (T3010L) following its protocol for cultured mammalian cells.

The coding region of SURF4 in the incorporated landing pad was extracted by PCR with a pair of primers spanning it, using the NEBNext Ultra II Q5™ Master Mix (NEB M0544L). The forward primer starts 108 bp upstream of the start codon, which is ∼37bp upstream of the original AttB site of the landing pad; The reverse primer extends 81 bp downstream the stop codon of SURF4, together generating an amplicon of ∼1kb. To determine the optimal cycle number for the amplification, no more than 250 ng of genomic DNA was tested in 25 μl PCR reactions at 28, 30 and 32 cycles of PCR, and ran on 1.5% agarose gels for estimation of the least cycle number that produces abundant 1kb product. Finally, roughly 2/3 of the collected genomic DNA were amplified in the same 25 μl PCR reactions at their optimal cycle numbers, which was near 32 cycles. The PCR reactions were then pooled together and ran in agarose gels for separation of the 1kb band and extraction using QIAquick Gel Extraction Kit (QIAGEN 28704). The purified 1kb amplicon containing the SURF4 CDS were then submitted to either CD Genomics or University of Michigan BRCF’s Advanced Genomics Core for shotgun sequencing. CD Genomics used mechanical shearing (experiments E3F77 and E3F79), while Advanced Genomics Core used enzymatic shearing (experiments E5F79 and E6F77), to fragment the 1kb amplicon into sequencing libraries with insert size of around 150bp for Illumina PE150 mode sequencing in a shared Novaseq sequencer. At least 28.9 million paired-end reads were recorded and analyzed in the next section.

### DMS: data analysis

The sequencing data (fastq records) of DMS experiments and also the DMS variant library on the plasmid were first processed into codon counts at each residue positions of SURF4 using an in-house software that is published alongside this study, names as *dmstar*. Briefly, the paired reads from sequencer were first merged for the correctly overlapping regions. Only exactly matched bases were accepted, no correction based on base quality. To mitigate the trend of decreasing accuracy at the end of the reads (Hojer, Alneberg et al. 2026), after passing the minimum overlapping length of 30 nt, any mismatches within 5 bases from the ends would be trimmed from within. Then the overlapping region, with the high precision from two reads directions, was aligned by minimap2 (mappy) (Li 2018, Li 2021), with a minimum of 20 bp aligned length, to the template which was the WT version of the PCR product. Then the aligned sequence was counted for all the actual 3-nt SURF4 codons it covered, and these counts for all the read pairs going through this process were added up to the total variant count tables for each of the input, low10 and high10 samples. The codon counts for the high10 sample were paired with the input sample, and 4 such pairs from 4 biological repeats (E3F77, E3F79, E5F79 and E6F77) were analyzed by Rosace-AA (Rao, Xin et al. 2024, Rao, Wang et al. 2026) for an aggregated enrichment score for each amino acid variant at each position. The “model 3” of Rosace-AA’s vignette was used with its default four chains, 1000 warmup and 1000 sampling iterations per chain, with synonymous mutations pooled as WT residues (the actual WT codon counts did not enter Rosace-AA). The DMS High10-derived **impairment scores** are the Rosace-AA scores, while the Low10-derived **impairment scores** are (−1) x Rosace-AA scores. For Rosace-AA analysis, we treated the synonymous mutations separately from the WT codons because in this sequencing strategy, the WT codons accounts for >99% of codons detected because at most 1 codon should be detected in each read pair record. As a result, most WT **impairment scores** in **Fig. 2A and S3A** were not gray (missing values) because they reflect the scores of synonymous variants. The zero of **impairment scores** was set by Rosace-AA’s normalization using the pooled synonymous counts across all positions. In the heatmap, the gray diagonal line in each variant block indicates a descriptive relative error level derived from the SD of Rosace-AA results, using length = min(SD / (80 percentile impairment score −20 percentile impairment score), 1) where the length of 1 means the full diagonal length. The scripts for Rosace-AA analysis and subsequent plot generation are provided in Supplementary Materials. BioPython (Cock, Antao et al. 2009) was used in this study.

### Predicted structures by AlphaFold

The AlphaFold structure of SURF4 WT was obtained from AlphaFold Protein Structure Database hosted on EMBL-EBI, entry AF-O15260-F1, Version v6. (Jumper, Evans et al. 2021, Bertoni, Tsenkov et al. 2026)

The AlphaFold prediction of SURF4-Sec24A complex structure was predicted with AlphaFold Server hosted by Google (Abramson, Adler et al. 2024). The complete protein sequence of human SURF4 (Uniprot O15260-1) and Sec24A (Uniprot O95486-1) were input as protein entries. The version with lipids (**Fig. S7A**) was input with additional 50 molecules of oleic acid and 50 molecules of palmitic acid. The random seeds were both 1294581228.

The structural models presented in **Fig. 1C, 3, 4C, 6B** were generated by ChimeraX 1.12 (Meng, Goddard et al. 2023).

### Rosetta energy calculations

We chose Rosetta for its ability to explicitly consider the membrane environment (Barth, Schonbrun et al. 2007, Fleishman, Leaver-Fay et al. 2011, Tyka, Keedy et al. 2011, Alford, Leman et al. 2015, Samanta and Gray 2024). Starting with the SURF4 WT structure by AlphaFold as obtained in the previous section, the membrane coordinates were predicted by PPM 3.0 server (Lomize, Todd et al. 2022) with the selection of “Type of membrane: ER (mammalian)”, “Allow curvature: no”, “Topology (N-ter): in” (cytoplasmic). The output pdb file was cleaned up for input (WT input) to Rosetta 3.15 procedures. Overall, the WT input was first put through a FastRelax process for an optimized fold in Rosetta, and then put through a second FastRelax process after introducing the residue mutant using MutateResidue. Both stages used Franklin2023 energy function, default lipid composition (DLPC) and geometry (slab), without coordinate restraint penalty, 2 internal FastRelax repeats. Each internal FastRelax uses max_cycles=200 for the first stage and after introducing the mutation, max_cycles=400 for the second stage. To cover sufficient diversity of the Rosetta predicted structures, we used repeats with different random seeds in the two stages of FastRelax.

In detail, the WT input was first processed with FastRelax using 1000 different random seeds. This generated a collection of Rosetta-relaxed WT conformations. To select for the representative conformations, a partitioning around medoids (PAM) clustering with K=4 was performed on these 1000 WT relaxed structures using pairwise RMSDs calculated after optimal superposition of the 155 transmembrane alpha-carbon atoms. The 4 medoid structures from the 4 clusters were selected as the starting points of the MutateResidue and the second FastRelax stage. Each of the medoids was first introduced one of all the possible single residue substitutions over SURF4 with MutateResidue, or just kept unchanged as the WT, and then processed through the second FastRelax stage, repeated with 3 fixed random seeds. This produced 4 (WT medoids) x 3 (random seeds) x 269 (aa) x 19 (substitutions) = 61332 predicted variant structures and 4 x 3 WT structures as the results of the second FastRelax stage. The final Rosetta Energy difference (ΔRE) for each variant at each position for plotting and analysis was calculated with the same Franklin2023 all-atom energy function as the average of the Rosetta Energy difference of the 4 x 3 pairs of variant structures from their corresponding WT structures, both from the second stage results.

### Evolutionary analysis

We used EVCouplings (Hopf, Ingraham et al. 2017, Hopf, Green et al. 2019) to derive mutation effect predictions and residue-level conservation calculations from the aligned sequences. In detail, we first submitted a task using SURF4 (O15260) as the input sequence. We then selected bitscore 0.7 for closer homologs because many other alignments lack the entire 8 transmembrane domains as human SURF4. The EVCouplings mutation effect predictions were then directly plotted as a mutational fitness landscape (**Fig. S8**). To calculate residue-level amino acid conservation (**Fig. 6**), we first filtered the bitscore 0.7 aligned sequences through a loose aligned length filter of >=184 which equals the total length of the transmembrane domain regions of human SURF4. To reproduce the same weighing of the aligned sequences to balance the representation, we used the EVCouplings v0.2.1 on Github to locally reproduce the weighing of aligned sequences with the same default setting of identity_threshold=0.80, and then calculated the conservation score at each well-covered position (residues 1-5 excluded due to poor coverage) as one minus the normalized Shannon entropy (Shannon 1948, Sander and Schneider 1991, Valdar 2002) of sequence-identity-weighted amino acid frequencies.

EVCouplings provided two models to calculate the mutational effects for each single residue substitution (**Fig. S8A, S8B**). They highlighted many of the immutable residues as the DMS, although the overall correlation with DMS was weak (**Fig. S8C**). This is acceptable, especially given that the DMS used only one cargo, PCSK9, as the functional readout, while SURF4 may serve a wide range of cargos that probably differ by species.

### AlphaMissense scores

The Pathogenicity predictions for all single residue substitutions in SURF4 were downloaded from AlphaMissense Database (Cheng, Novati et al. 2023, Tordai, Torres et al. 2024) by Searching SURF4 (O15260).

### Generative model usage declaration

None of the figures were generated by image generation models. The text in the article body, from title to the methods section, was human-generated in Microsoft Word with references annotated with Endnote 21. However, this study benefited from interaction with large language models (LLMs) regarding idealization, methodology, programming, and analysis. The LLM models used in the study were mostly from Github Copilot in VS Code, using a wide range of models provided by it through the year 2025 to 2026, including but not limited to Claude 3.7 Sonnet, Claude Opus 4.6, Claude 5 series, GPT-5.6 series, GPT-6 series, GPT-6.1 series and Gemini 2.5 series. The core algorithm (main_workflow.py and its dependents) of *dmstar* was written by human with assistance from LLMs and completely proofed by human. The scripts for plot generation for figures from raw data were attached in the Supplementary Materials, and prepared with the assistance of LLMs.

## Supplementary files

Raw data and analysis code are available upon request. The *dmstar* program code can be found following the link in the accompanying paper of *dmstar*.

Plasmid list

|  |  |
|---|---|
| W2026-D-01 | AttB-EGFP |
| W2026-D-02 | pCAG-NLS-HA-Bxb1 |
| W2026-D-03 | pDEST PCSK9-GFP-2A-A1AT-mCh |
| W2026-D-04 | AttB-mCherry |
| W2026-D-05 | AttB-SURF4 DMS library |
| W2026-D-06 | AttB-SURF4 WT-LIB template for library |
| W2026-D-07 | pcDNA3.1-two-color-reporter-T2A-Hygro |
| W2026-D-08 | pTwist-CMV-FLAG-Vector_Puro |
| W2026-D-09 | pTwist-CMV-FLAG-SURF4_Puro |
| W2026-D-10 | CMV-FLAG-SURF4-G160D |
| W2026-D-11 | CMV-FLAG-SURF4-G161P |
| W2026-D-12 | CMV-FLAG-SURF4-R162A |
| W2026-D-13 | CMV-FLAG-SURF4-G198L |
| W2026-D-14 | CMV-FLAG-SURF4-V252F |
| W2026-D-15 | CMV-FLAG-SURF4-V252Y |
| W2026-D-16 | CMV-FLAG-SURF4-G258P |
| W2026-D-17 | CMV-FLAG-SURF4-R162D |
| W2026-D-18 | CMV-FLAG-SURF4-P257A |
| W2026-D-19 | CMV-FLAG-SURF4-K265A |
| W2026-D-20 | CMV-FLAG-SURF4-G125W |
| W2026-D-21 | CMV-FLAG-SURF4-R162W |
| W2026-D-22 | CMV-FLAG-SURF4-E50D |
| W2026-D-23 | CMV-FLAG-SURF4-L208Q |
| W2026-D-24 | CMV-FLAG-SURF4-P26D |
| W2026-D-25 | CMV-FLAG-SURF4-N88Q |
| W2026-D-26 | CMV-FLAG-SURF4-N4A |
| W2026-D-27 | CMV-FLAG-SURF4-L165N |
| W2026-D-28 | CMV-FLAG-SURF4-G256stop |
| W2026-D-29 | CMV-FLAG-SURF4-G126W |
| W2026-D-30 | CMV-FLAG-SURF4-R162Y |
| W2026-D-31 | CMV-FLAG-SURF4-R162I |
| W2026-D-32 | CMV-FLAG-SURF4-R162F |
| W2026-D-33 | CMV-FLAG-SURF4-R162T |
| W2026-D-34 | CMV-FLAG-SURF4-G256M |
| W2026-D-35 | CMV-FLAG-SURF4-E264S |
| W2026-D-36 | CMV-FLAG-SURF4-L65W |
| W2026-D-37 | CMV-FLAG-SURF4-F180N |
| W2026-D-38 | CMV-FLAG-SURF4-L251N |
| W2026-D-39 | CMV-FLAG-SURF4-L249H |
| W2026-D-40 | CMV-FLAG-SURF4-L72G |
| W2026-D-41 | CMV-FLAG-SURF4-D263I |
| W2026-D-42 | CMV-FLAG-SURF4-I110K |
| W2026-D-43 | CMV-FLAG-SURF4-I110A |
| W2026-D-44 | CMV-FLAG-SURF4-A214I |
| W2026-D-45 | CMV-FLAG-SURF4-F98stop |
| W2026-D-46 | CMV-FLAG-SURF4-C61V |
| W2026-D-47 | CMV-FLAG-SURF4-I215G |
| W2026-D-48 | CMV-FLAG-SURF4-R52F |
| W2026-D-49 | CMV-FLAG-SURF4-R43A |
| W2026-D-50 | CMV-FLAG-SURF4-T242stop |
| W2026-D-51 | CMV-FLAG-SURF4-T105stop |
| W2026-D-52 | CMV-FLAG-SURF4-E39F |
| W2026-D-53 | CMV-FLAG-SURF4-K265I |
| W2026-D-54 | CMV-FLAG-SURF4-V163T |
| W2026-D-55 | CMV-FLAG-SURF4-A214I |
| W2026-D-56 | CMV-FLAG-SURF4-T36W |
| W2026-D-57 | CMV-FLAG-SURF4-M44P |
| W2026-D-58 | CMV-FLAG-SURF4-G198V |
| W2026-D-59 | CMV-FLAG-SURF4-L159stop |
| W2026-D-60 | CMV-FLAG-SURF4-T201stop |
| W2026-D-61 | CMV-FLAG-SURF4-K200H |
| W2026-D-62 | CMV-FLAG-SURF4-G188stop |

## Supplemental Figures

**Figure S1.**
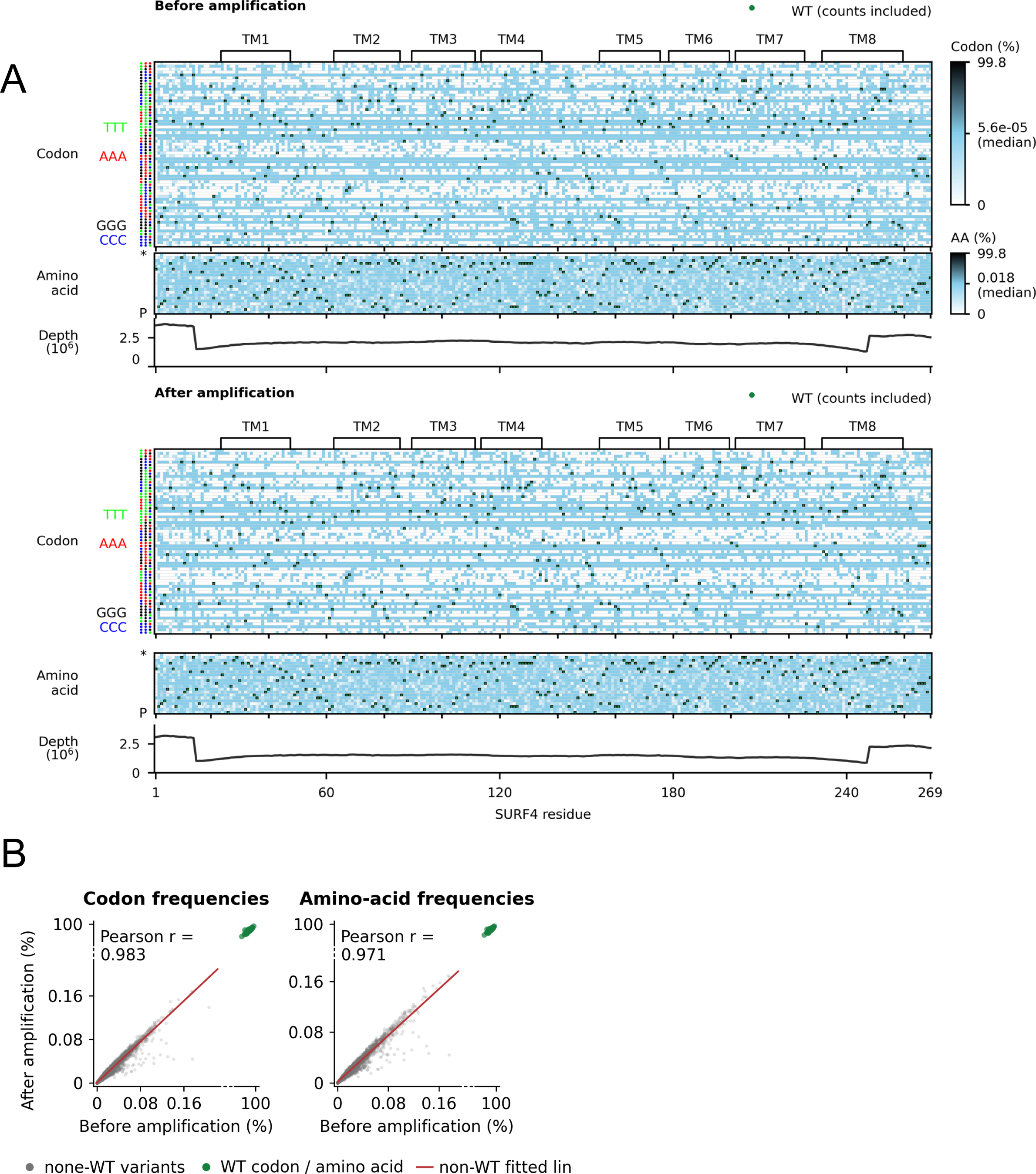
Validation of codon and amino acid coverage of the DMS library before and after amplification. The SURF4 coding region in the DMS library was deep sequenced, and processed to show (A) the frequency of each codon or amino acid at each residue position, and the total sequencing depth per residue position. (B) These frequencies before and after amplification were compared at codon and amino acid levels. The fits (red lines and Pearson r) excluded the WT.

**Figure S2.**
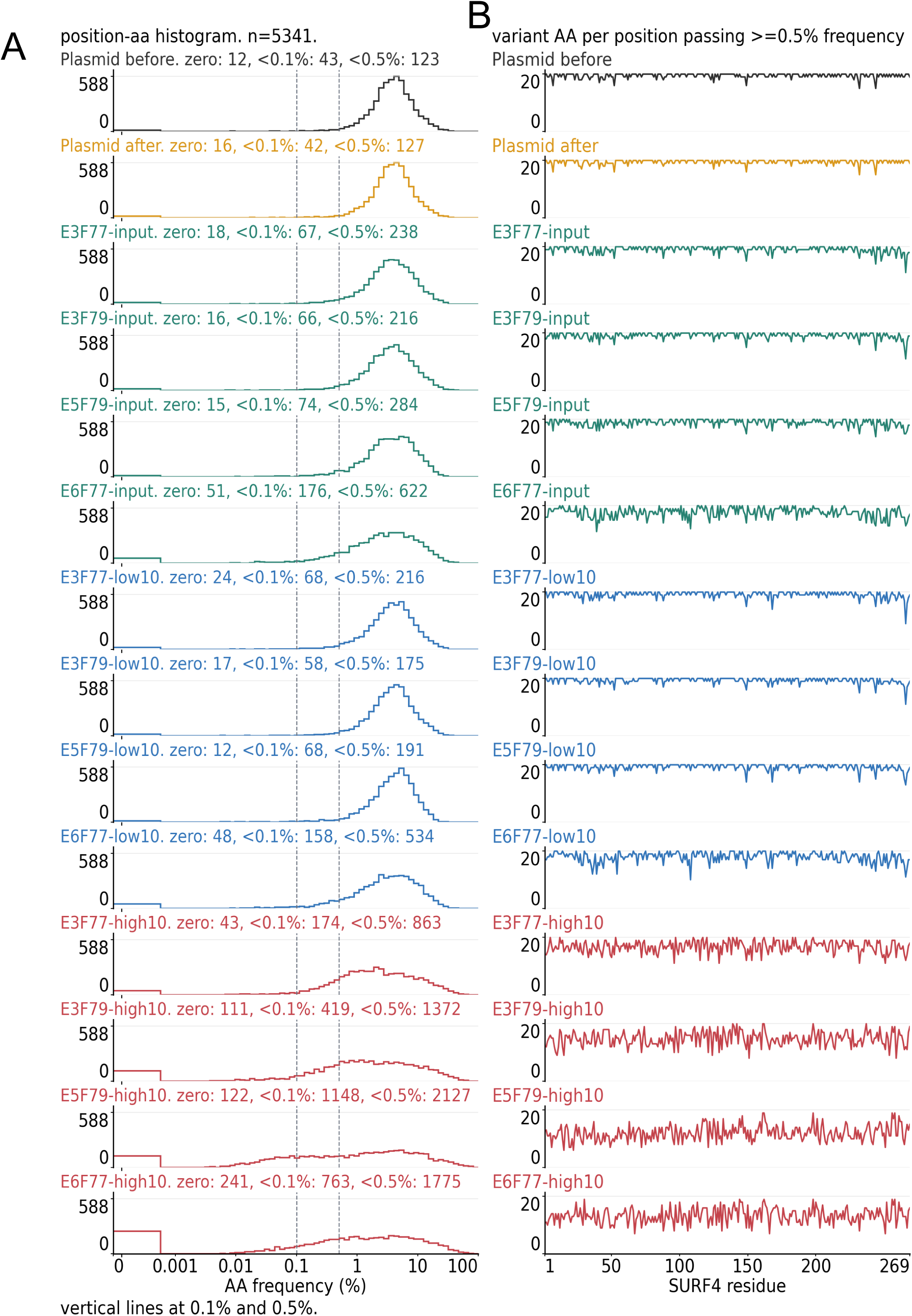
Sequencing coverage at position and amino acid levels. Considering all synonymous and missense variants for SURF4 excluding the first methionine (268*19+249), at each position, the detected frequency of each amino acid is collected for (A) the distribution of frequency and (B) the number of variants detected at least 0.5% for each position.

**Figure S3.**
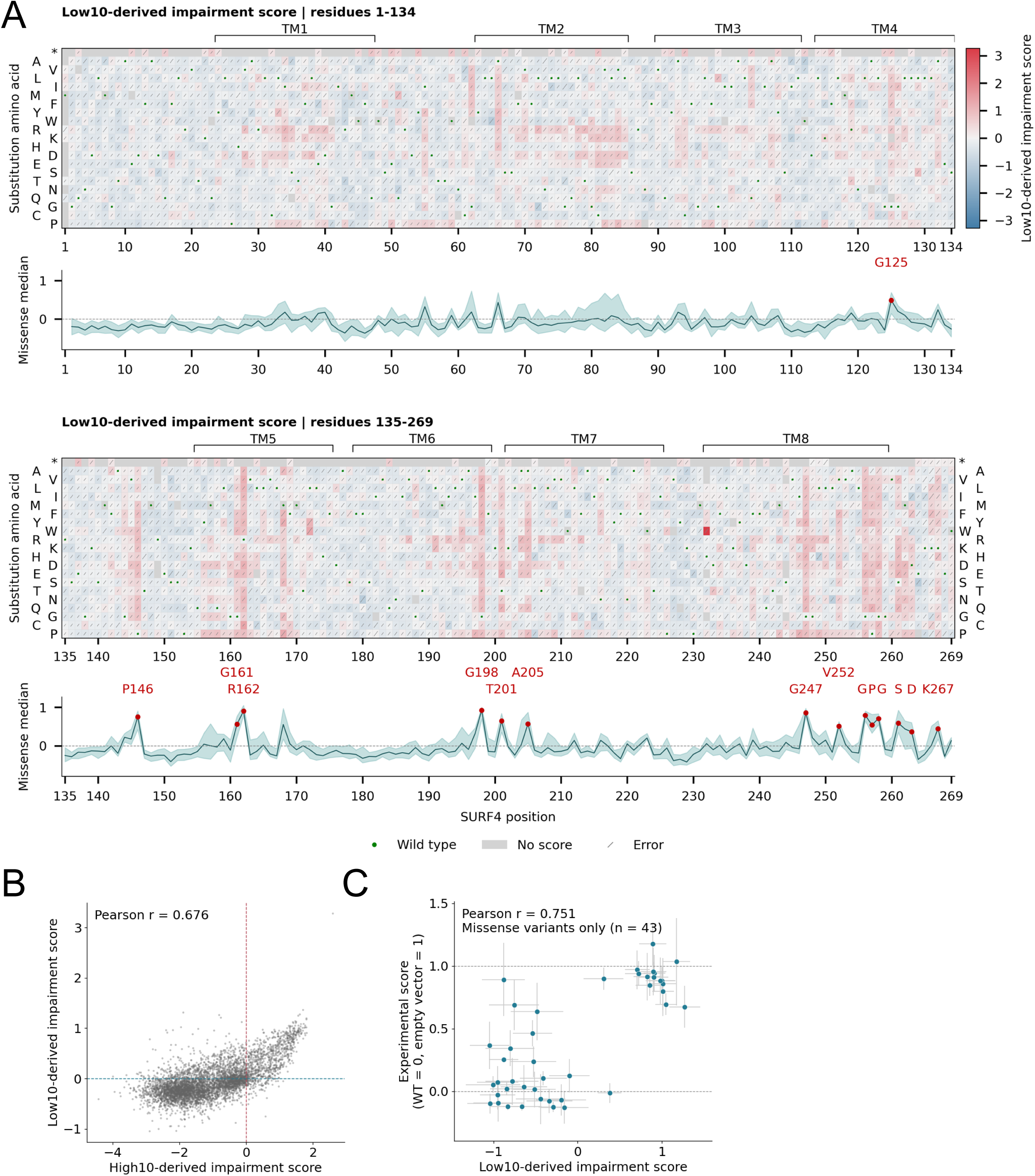
Functional landscape of SURF4 revealed by DMS, derived from the Low10 sorted cells. (A) The heatmap of the impairment scores for single amino acid substitutions, derived from the Low10 sorted cells, calculated by (−1) x Rosace-AA scores (see Methods). The brackets above the heatmap indicate the location of each transmembrane domain. Green dots indicate the WT residues, while the impairment scores for WT were derived from the synonymous variants if applicable. Gray blocks indicate missing scores as calculated by Rosace-AA. Though stop codons (top row, *) were not included in the synthetic library design, a small number were still detected, presumably due to sequence errors during synthesis and/or PCR amplification. The gray diagonal lines in the blocks indicate relative error (see Methods). The median impairment scores of missense variants for each position are plotted below the heatmap, and the light blue indicate 20%-80% range. Select positions discussed in the text are labeled on the median plot. The gray dashed line indicates 0. (B) The impairment scores of missense variants derived from Low10 and High10 sorted cells are compared. (C) Selected variants were transiently expressed in the PCSK9 reporter cell line for 1 day and collected for flow cytometry analysis of the EGFP / mCherry intensity ratio. The individually measured median EGFP/mCherry ratios of 43 missense variants were normalized and correlated with the corresponding Low10-derived impairment scores. Error bars are SD.

**Figure S4.**
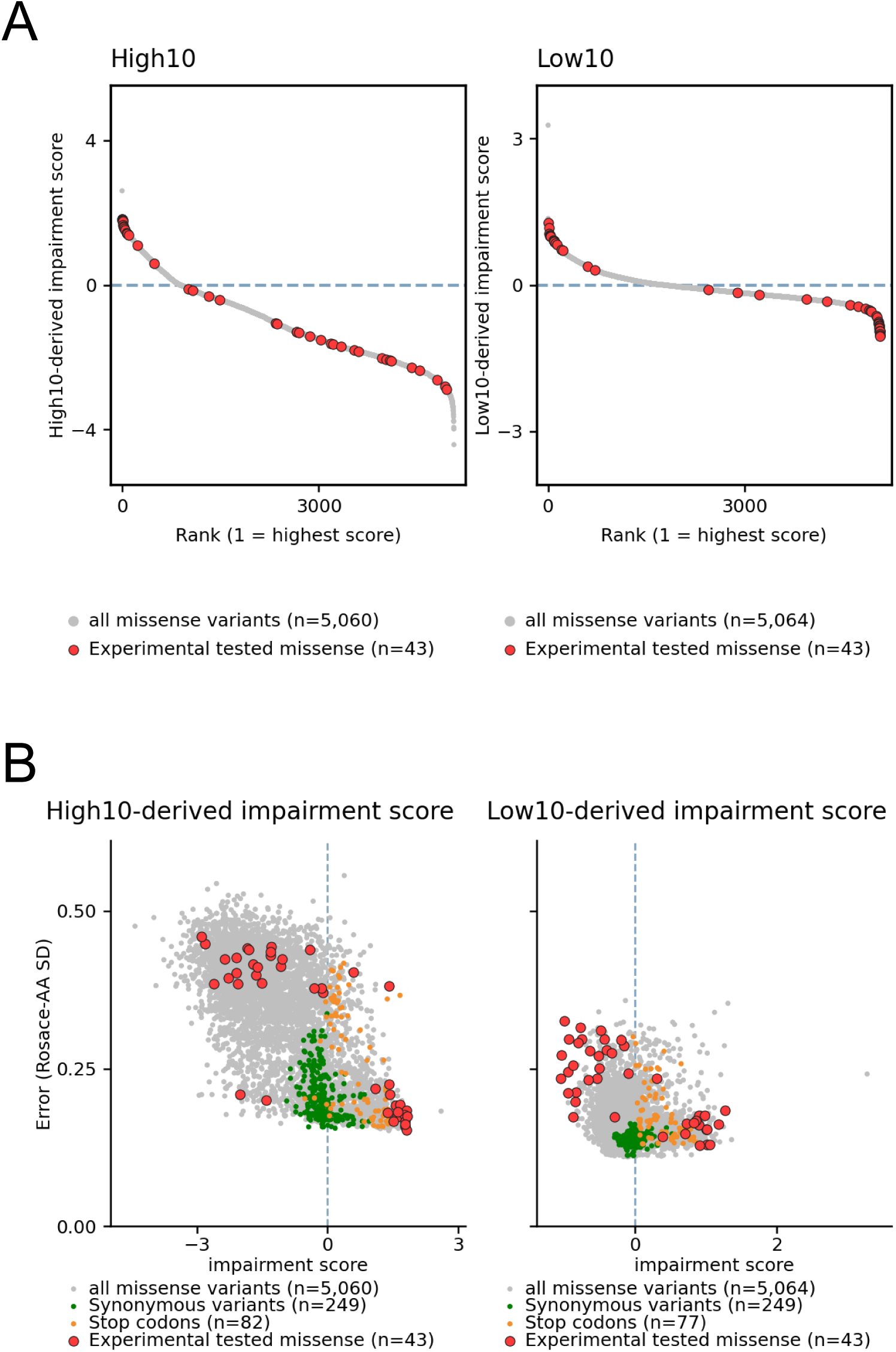
The distribution of experimentally tested variants. (A) The rank-score plot of the variants using disruption scores derived from either High10 or Low10 sorted cells. (B) Each missense variants were plotted for their error and scores. The experimentally tested missense variants are highlighted by red in all plots.

**Figure S5.**
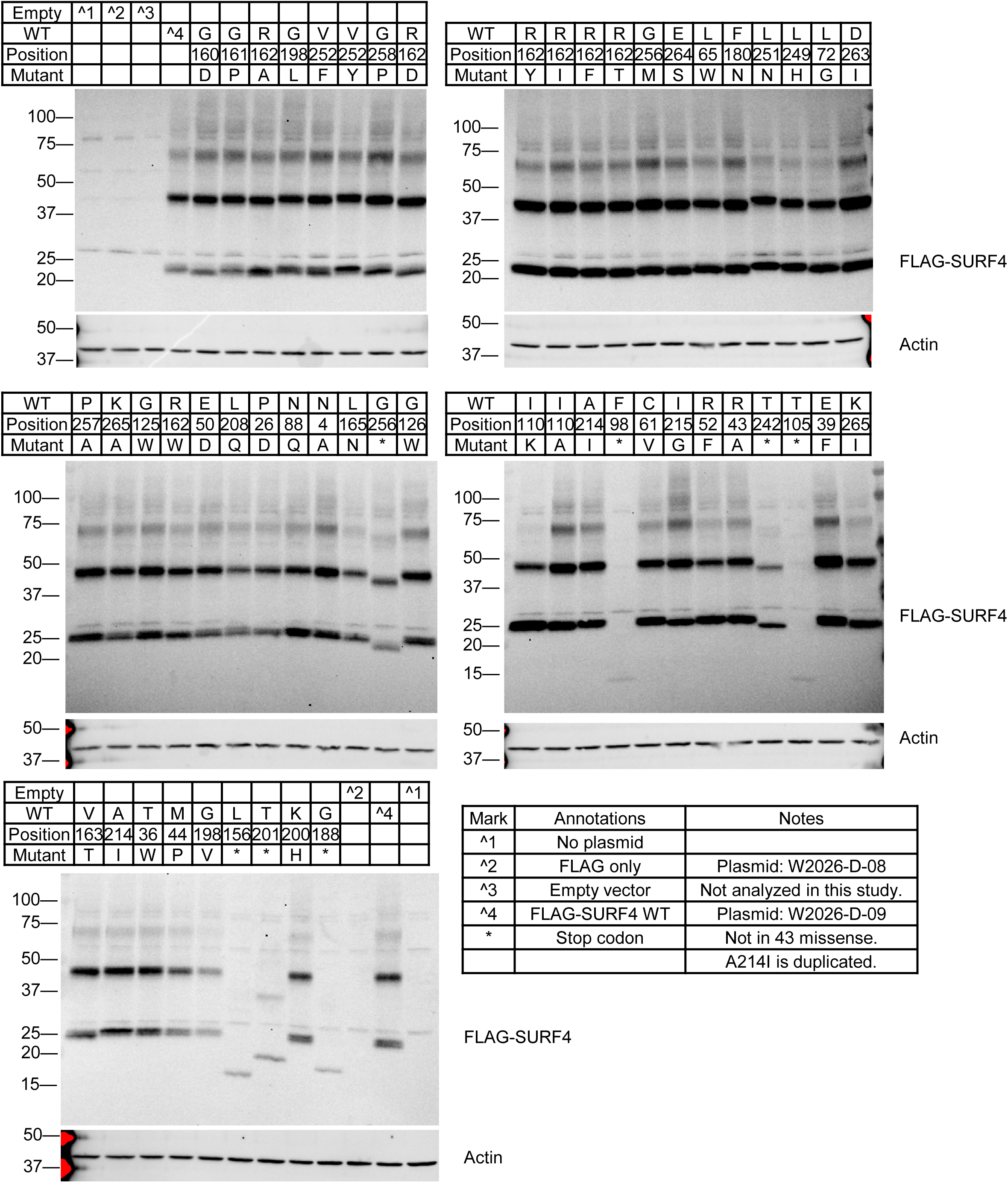
Verification of expression of FLAG-SURF4 in cells. The cells used for flow cytometry measurement of individual variant effects (Fig. 2B**, S3C**) were assayed for immunoblot against the FLAG-SURF4 from the cell lysate. This is a representative result of three repeats. The ladder-like pattern of SURF4 has been observed previously (Wang, Wang et al. 2021).

**Figure S6.**
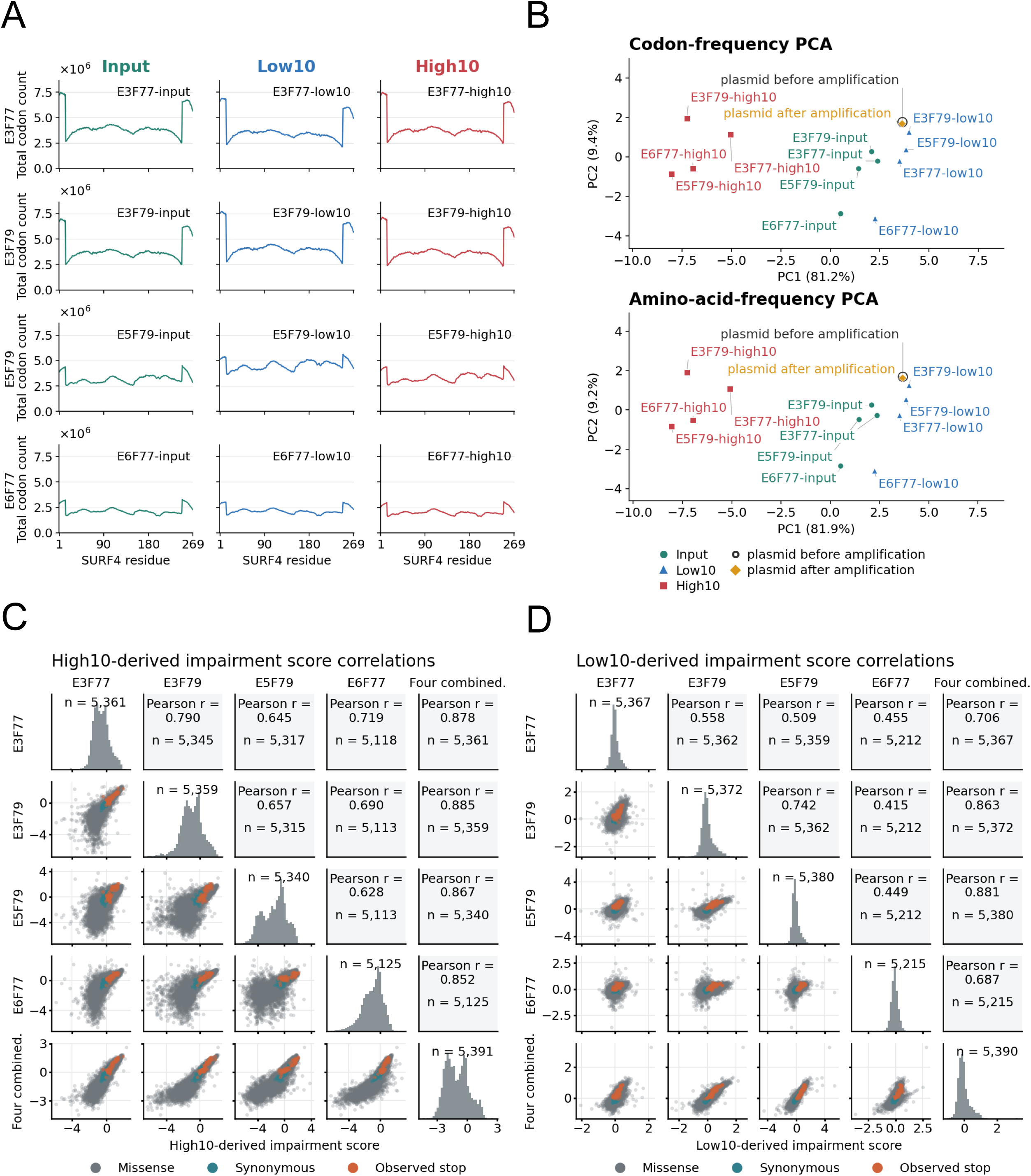
The quality and comparison of individual sequencing results. (A) The total sequencing depth at each codon position along the SURF4 CDS is presented for four experiments: E3F77, E3F79, E5F79, E6F77 and their three samples: Input, low10 and high10. (B) Principal component analysis of the codon and amino acid frequencies across the samples in (A) and the sequencing results of the DMS library on the plasmids. (C and D) Pairwise comparisons of impairment scores among four experiments (calculated individually) and the final (four combined, as in Fig. 2A and **Fig. S3A**)

**Figure S7.**
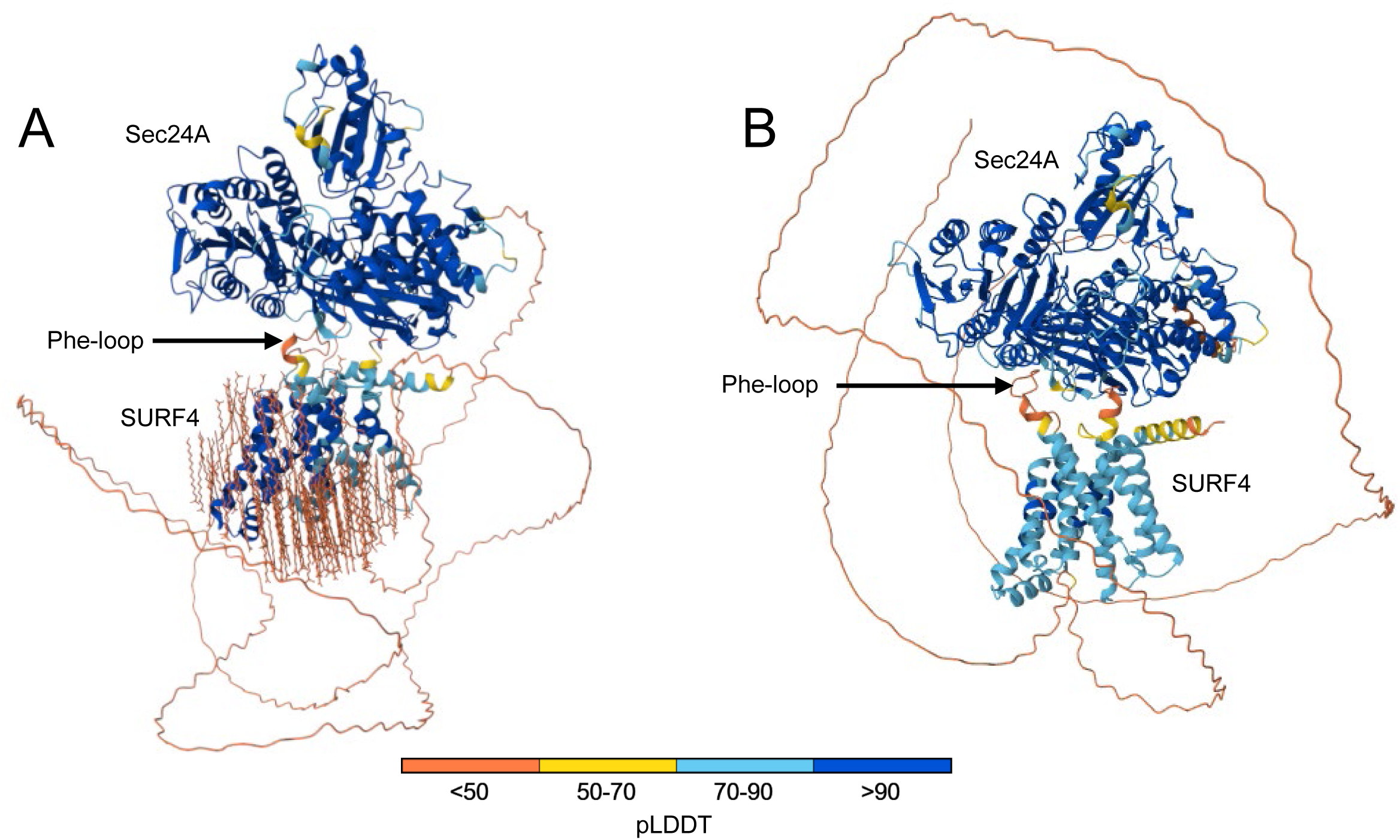
AlphaFold prediction of Sec24A-SURF4 complex. Obtained from AlphaFold Server (See Methods).

**Figure S8.**
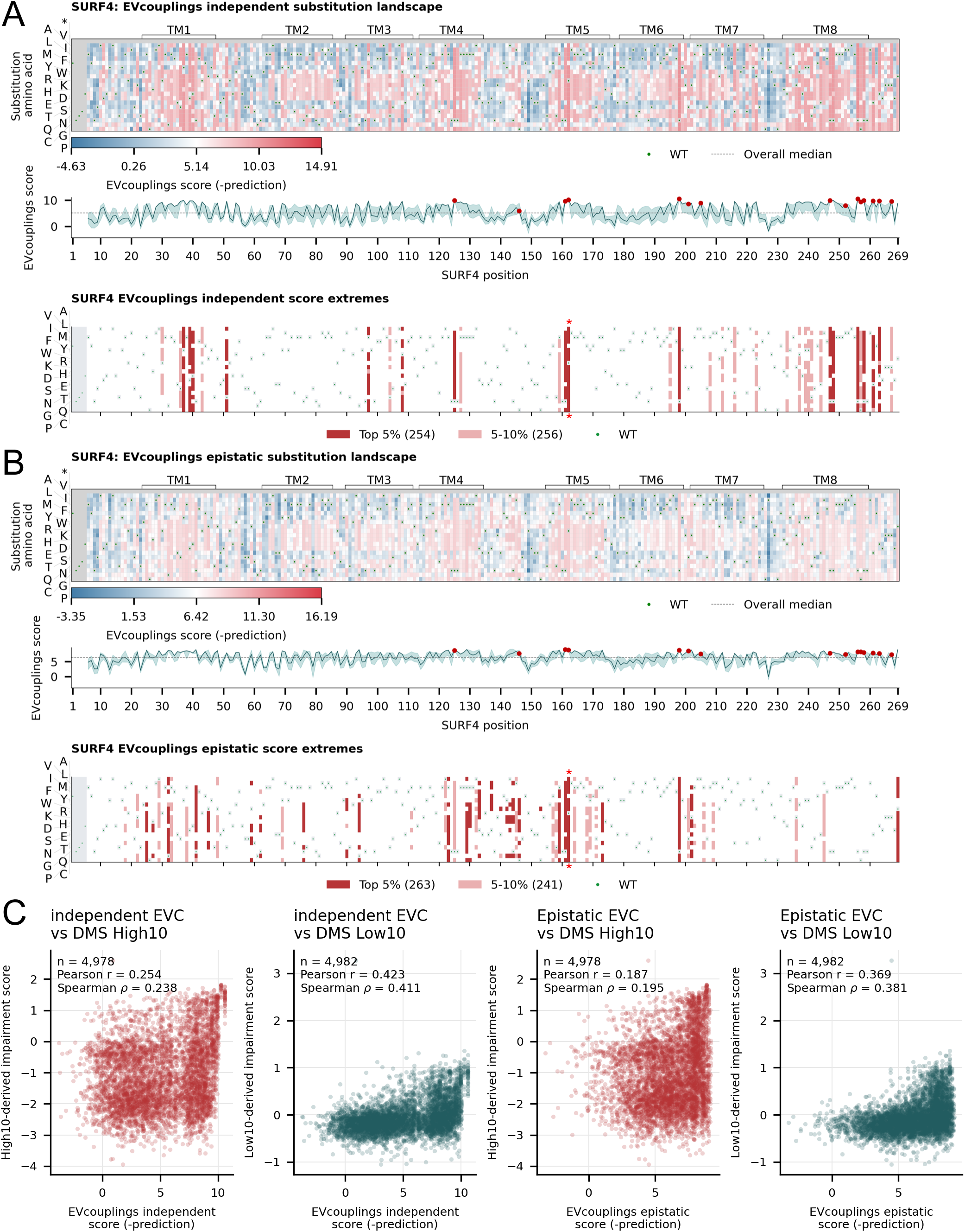
The substitution landscapes predicted by EVCouplings. The EVCouplings mutation effects with the independent model (A) or the epistatic model (B) are plotted for all covered SURF4 variants. The positional medians with 20%-80% shade (red dots highlight the same residues as Fig. 2A), and the top-ranked variants (red asterisks denote R162), are plotted below. (C) The mutation effects of missense variants from the two models are compared with the impairment scores derived from the High10 or Low10 SURF4 sorted cells, pairwise.

**Figure S9.**
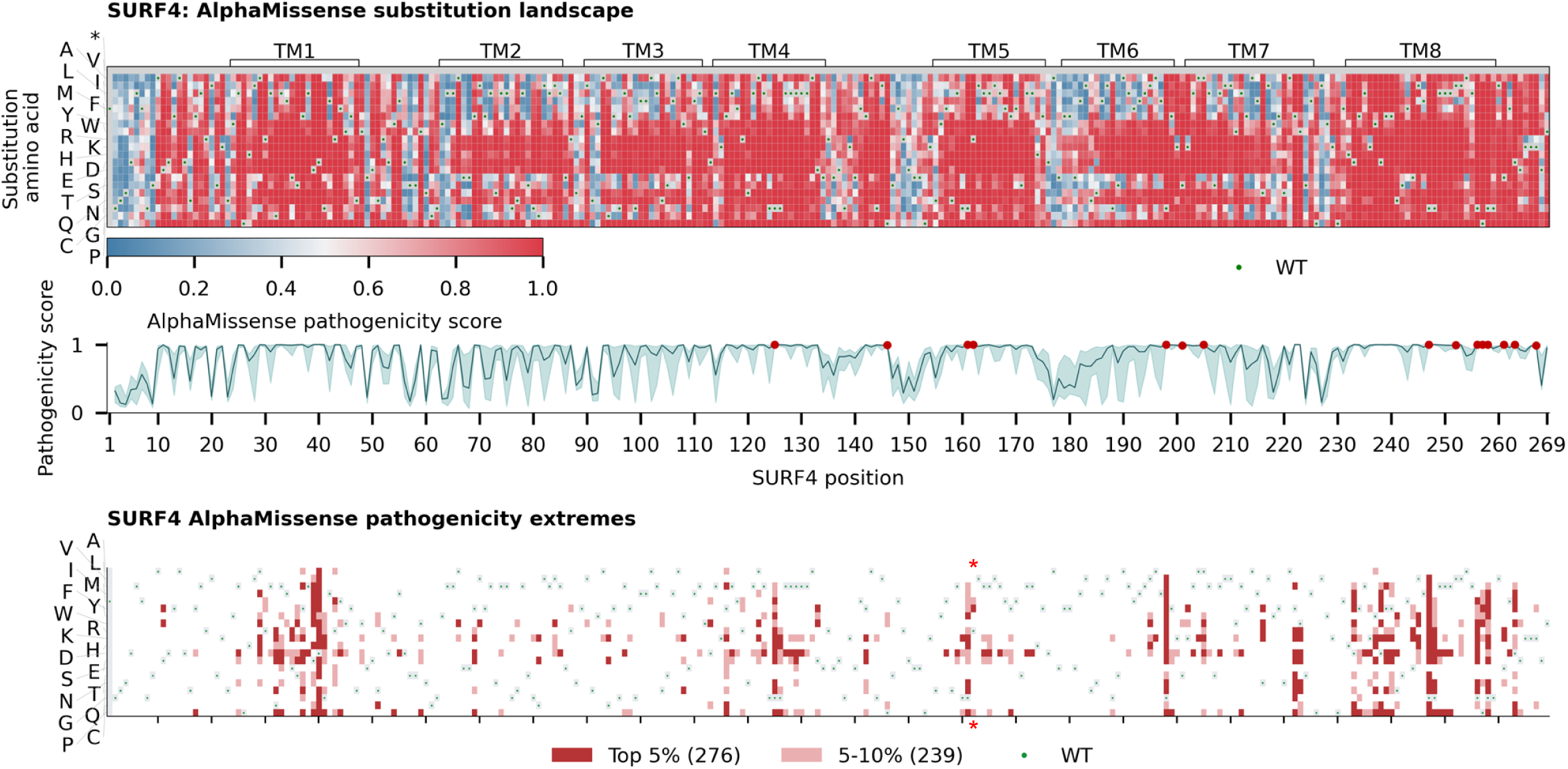
The substitution landscapes predicted by AlphaMissense. The AlphaMissense pathogenicity scores for missense variant are plotted for SURF4. The positional medians with 20%-80% shade (red dots highlight the same residues as Fig. 2A), and the top-ranked variants (red asterisks denote R162), are plotted below.

